# Accelerating Enzyme Engineering with EnzymeOS: A Unified AI-Native Platform

**DOI:** 10.64898/2026.12.17.774302

**Authors:** Waleed Osman, Ömer Faruk Kolçak, İsmail Gümüştop, İbrahim Çağrı Kurt, Mustafa Taha Koçyiğit

**Affiliations:** CureCraft Limited, London, N3 2LN, United Kingdom; Institute for Data Science and Artificial Intelligence, Boğaziçi University, Bebek, Istanbul, 34342, Türkiye; Department of Molecular Biology and Genetics, Boğaziçi University, Bebek, Istanbul, 34342, Türkiye; School of Systems Biology, George Mason University, 4400 University Drive, Fairfax, VA, 22030, United States

**Keywords:** Protein Language Models (pLMs), Machine Learning-Guided Directed Evolution (MLDE), Generative Protein Design, Zero-Shot Variant Effect Prediction, Metagenomic Sequence Mining, Active Learning

## Abstract

Computational protein engineering and metagenomic mining are changing how biocatalysts are found, but the work surrounding the generative step remains fragmented. Retrieving a family-specific corpus at metagenomic scale, screening candidates for family membership and for novelty at the same time, and reducing the survivors to the number of wells an experiment actually has are still assembled by hand, per laboratory and per project. We present EnzymeOS, an end-to-end computational platform that places high-throughput metagenomic discovery, family-specific generative design, and machine-learning-guided directed evolution (MLDE) behind one interface. It is built on the CureCraft Atlas, a repository of ∼26 billion deduplicated natural sequences searched by profile and single-sequence homology, with structure-based search run against public structure databases. EnzymeOS is an in silico filter. In the design campaign reported here it reduces 5,000 generated sequences to a 96-member plate, reporting the yield of every stage, the predicted structural confidence of the survivors and their catalytic-site composition. We further report a scoring module that reproduces published ProteinGym zero-shot values to the resolution at which those values are published, and an MLDE benchmark showing that the better surrogate model depends on library design rather than holding universally. All results are computational; no sequence reported here has been assayed.

## Introduction

Enzyme engineering now draws on two converging capabilities: mining natural biodiversity at metagenomic scale for new scaffolds, and machine learning that predicts, generates and optimises sequences. Zero-shot variant-effect prediction with protein language models [1–4] narrows the mutational search space before any experiment [5]; machine-learning-guided directed evolution navigates fitness landscapes from few measurements [6]; and generative models, both autoregressive [7–9] and inverse folding [10, 11], design sequences outright [12, 13]. Each is strong alone. Assembling them into a campaign is not.

Here we present EnzymeOS (Figure 1; https://enzymeos.curecraft.co), a platform that unifies these functions in an automated Design-Build-Test-Learn workflow: discovery across the 26-billion-sequence CureCraft Atlas, family-specific pLM fine-tuning, fixed-backbone inverse folding, zero-shot scoring and an MLDE loop. Existing platforms cover parts of this cycle; Section 5 and Table 2 set out the comparison.

What is missing is rarely the proposal step, since generative models already produce plausible sequences. It is the work assembled by hand around them: retrieving a family-specific corpus at metagenomic scale, filtering candidates for family membership and novelty at once, triaging survivors to the number of wells an experiment has, and returning assay results in a form the next round can use. Each step is routine and collectively they are why a campaign takes months. EnzymeOS addresses that surrounding workflow rather than the generative step.

**Figure 1.**
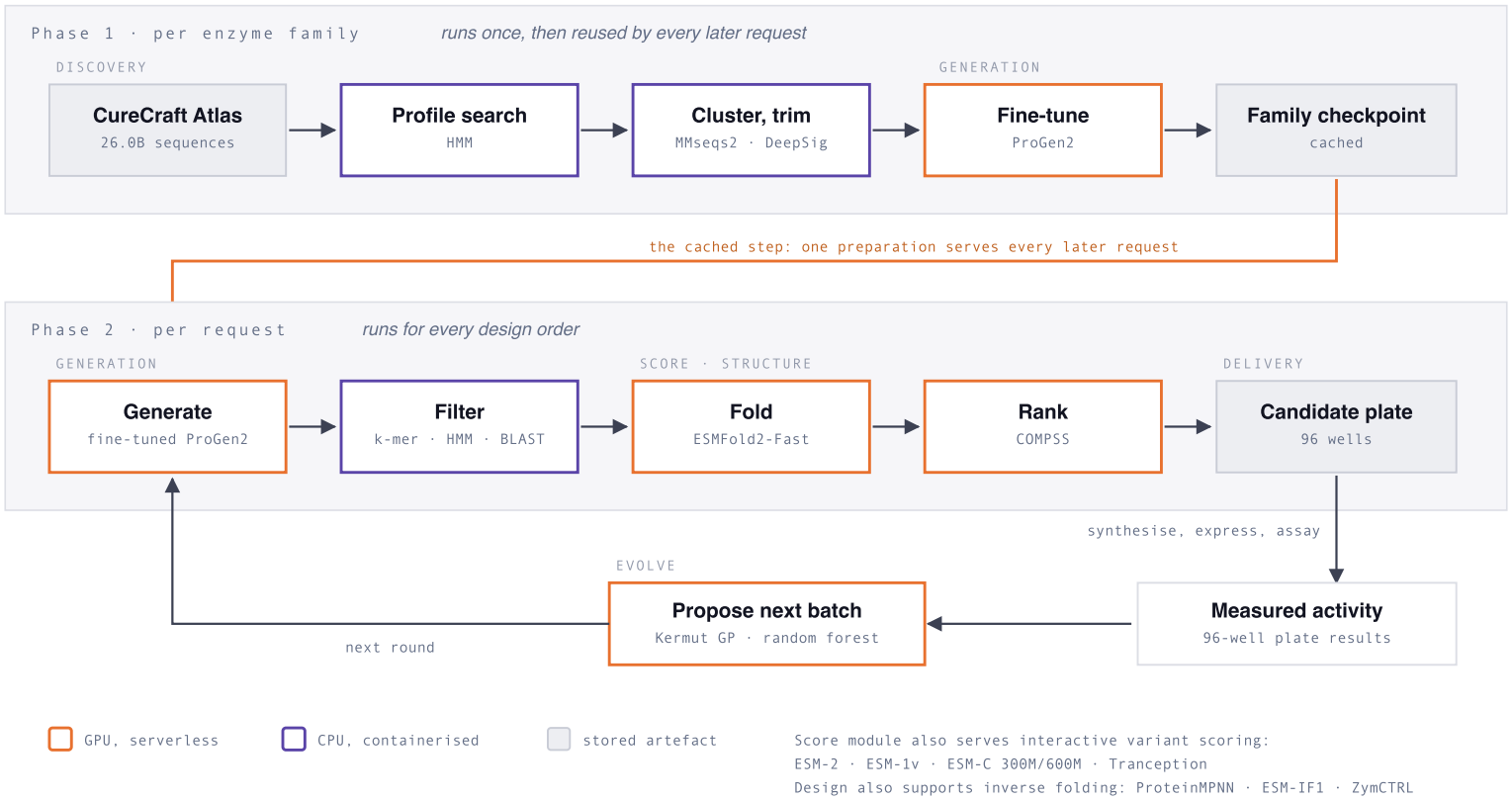
The EnzymeOS pipeline. Work is split into two phases. **Phase 1** runs once per enzyme family: homologs are mined from the CureCraft Atlas with a profile HMM search, clustered and trimmed to a training corpus, and used to fine-tune ProGen2. The resulting checkpoint is cached, so the cost is paid once and every later request for that family reuses it. Phase 2 runs per request: the fine-tuned model generates candidates, which pass a sequential filter cascade, are folded with ESMFold2-Fast, and are ranked by COMPSS into a 96-well plate. The return path from the bench to the MLDE module, which would take measured activity and propose the next batch, is the one step of the design-build-test-learn loop that this work does not exercise: the MLDE module is benchmarked on published fitness landscapes (Section 4.3), not on new measurements, so that arrow is prospective. Outline colour marks the compute lane: GPU work runs as serverless remote functions, CPU work in containers on the orchestrating host. The Score and Design modules additionally serve interactive use, listed below the diagram. Alt text: Two-phase flow diagram of the EnzymeOS pipeline. Phase 1, run once per enzyme family, runs left to right: a profile HMM search of the CureCraft Atlas, clustering and trimming to a training corpus, and fine-tuning of ProGen2 to a cached family checkpoint. Phase 2, run per request, runs from that checkpoint through candidate generation, a sequential filter cascade, structure prediction with ESMFold2-Fast, and COMPSS ranking into a 96-well plate. A dashed arrow returns from the plate to the MLDE module to mark the bench-to-model step this work does not exercise. Box outline colour distinguishes GPU work run as serverless remote functions from CPU work run in containers on the orchestrating host. A row beneath the diagram marks the Score and Design modules as also serving interactive use.

### Scope

EnzymeOS is an *in silico* filter. What it produces is a ranked, plate-sized set of candidates for a laboratory to test, and the contribution reported here is the reduction that produces it: 5,000 generated sequences narrowed to the 96 a single plate holds, with the yield of every filter stage stated. Every result in this paper is computational: reproduction of published benchmarks, profile and structural screening of retrieved and generated sequences, and paired perplexity comparisons. We make no claim about the activity, stability or expression of any sequence named here, and the active-learning loop is benchmarked on published fitness landscapes rather than closed against new measurements. Section 5.4 sets out what follows from that.

Five measurements support that account, each established in the section that reports it. Retrieval runs against a 26-billion-sequence corpus assembled from public sources, and for the same query it returns roughly 2.5 times the filtered hits of its largest single constituent source. The scoring module reproduces published zero-shot variant-effect values to within 0.0005 on the 201 assays that fit the models’ context window, which establishes a faithful implementation and is not a claim of improved prediction. Expert-curated HMM profiles retrieve functionally different sequences from automated ones: 266 of the 999 curated-profile representatives carrying a functional prediction are classified as PET hydrolases, where an automated InterPro profile returns none. Fine-tuning a generative model on mined homologs makes target-family enzymes three to five times more likely under the model where the corpus covers the family, an effect that is family-dependent rather than general. The better surrogate model for machine-learning-guided evolution depends on library design, reversing direction between single-mutation and combinatorial libraries under both acquisition policies we tested.

## Methods

EnzymeOS is five modules over one corpus, one set of checkpoints and one job layer: discovery, scoring, design, machine-learning-guided directed evolution, and the quality-control cascade between generation and a delivered plate. Full protocols, thresholds and calibration runs are in Supplementary Methods 6, written so each benchmark can be rerun. This section gives only the parameters and limitations the reported numbers depend on.

### Discovery Module

Discovery mines natural sequences from the CureCraft Atlas by profile homology search with HMMER [14], so the Atlas is always searched with a profile rather than a bare sequence. A hit must satisfy three criteria at once: E-value below 10^−5^, bit score at least 40, and query coverage above 0.70. Retrieved pools are reduced at 70% identity with CD-HIT [15], folded, annotated for EC number with CLEAN [16], and characterised by pLDDT and by TM-score against a reference with TM-align [17]. BLAST, and Foldseek [18] against the PDB [19], ESMAtlas [3] and AlphaFold DB [20], are also offered, but search those databases rather than the Atlas. ESMFold2-Fast [4] is the platform default, but the structures behind the discovery benchmark here were predicted with ESMFold v1 [3] on an external cluster rather than through the platform.

The Atlas holds **26**,**002**,**221**,**417 sequences**, assembled in two stages from six public sources and deduplicated by sequence hash, giving 11.53 billion representatives at 90% identity and 5.61 billion at 50% (Supplementary Methods 6.1.1).

Three properties bear on how retrieval results should be read. **Gene completeness is not uniform**: only the Logan v1.1 assemblies were restricted to complete open reading frames, so roughly two thirds of the corpus may contain fragments, excluded by the coverage threshold rather than by corpus composition. Deduplication is by sequence, not identifier, so records sharing an accession but differing in sequence are retained separately. And the V2 build is reported as executed rather than reproducible: its shards are archived and counted, but its orchestration scripts were never committed and its tool versions are not recorded.

### Scoring Module

Scoring predicts substitution effects without task-specific training data, using masked marginals [2] over three checkpoints pinned by published identifier: ESM-1v [2], ESM-2 at 650M [3] and ESM-C at 600M [4]. A substitution’s score is the mutant minus wild-type log-probability at a singly masked position, classified as beneficial above 0.5, deleterious below −0.5, neutral between.

Three properties govern how the benchmark numbers should be read.

#### Long targets are not scored in full-sequence context

Where a wild type exceeds 1,022 residues, the longest input ESM-1v’s learned positional embeddings accept once start and end tokens are added, each masked position is scored inside a 1,022-residue window centred on it, shifted inward near either end and tokenised afresh. The same rule applies to ESM-2 and ESM-C, whose relative position encodings extrapolate but degrade. Targets at or below 1,022 residues are scored in full context, so the rule changes nothing for most assays; Section 4.2 reports its consequences for the long ones.

#### Multi-site variants are reconstructed, not scored as sequences

For substitutions at positions *T*,

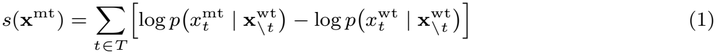

where 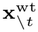 is the wild type with position *t* alone masked. This is Meier et al.’s masked-marginal score [2] with one difference: there all positions in *T* are masked together, whereas here each is masked on its own against an otherwise intact wild type. The two coincide for single substitutions. An assay is therefore scored in as many forward passes as it has distinct mutated positions rather than variants, so the 536,962 variants of `SPG1_STRSG_Olson_2014` need 55. This governs the 69 of 217 ProteinGym substitution assays containing multi-site variants, so reported variant counts are counts of reconstructed variants throughout. Fidelity to direct scoring was established over 800 comparisons, which agreed exactly to the precision of the stored scores in every case (Supplementary Methods 6.2).

#### Large assays are split across requests

A request accepts at most 100,000 mutations. Splitting is safe for the scores, which depend only on the wild-type context and the substitution, but not for rank correlations, which the service computes over the mutations it received. Rank statistics for such assays were recomputed once over the reassembled set.

### MLDE Module Benchmarking

The MLDE benchmark adapts EvolvePro [6]: embeddings from ESM-2 (650M) [3] and ESM-C (600M) [4] feed a random forest and Kermut [21], over 180 runs of up to 10 campaigns of 10 rounds acquiring 16 variants each. Because campaign indices are seeded identically across arms, every contrast is computed over the indices both arms completed, so the pairing is exact. Surrogate configurations, activity thresholds, dataset selection and the recomputation audit are in Supplementary Methods 6.3.

### Design Module

Structure-based design uses inverse folding, ProteinMPNN [10] and ESM-IF1 [11], with partial redesign so catalytic residues or whole interacting chains can be held fixed. Sequence-based design uses ZymCTRL [9] for zero-shot generation conditioned on an EC number and ProGen2 [8] for family-specific fine-tuning; the run reported here used ProGen2-small. Fine-tuning is orchestrated with Nextflow [22] (Figure S4) on Atlas-mined sequences clustered with MMseqs2 [23], with held-out splits and sampling as set out in Supplementary Methods 6.4.3.

Generated sequences pass a fixed sequential cascade before folding: non-canonical residues, *k*-mer repetition, signal-peptide trimming with DeepSig [24], a per-family hard length cap of max(350, ⌈1.10 *P*_99_⌉) residues, HMM bit score and coverage, BLAST coverage against the training corpora, and a novelty ceiling of 75% identity to the closest natural neighbour, which is the largest single reduction. Survivors are clustered at 70% identity and folded. Stage counts for the reported run are in Supplementary Table S10.

#### Two structure-derived measurements were annotations, not gates, in this run

pLDDT and catalytic-residue conservation were recorded for every folded model and carried forward, but neither removed anything, so the delivered plate contains candidates below pLDDT 80 and candidates whose catalytic residues are not fully conserved (Section 4.4). Selection was by COMPSS [25] rank alone, up to the 96-well capacity. The platform gates on both now, but that came after these results.

### COMPSS-based ranking

Candidates are ranked by an independent reimplementation of COMPSS [25], averaging within-pool percentiles of ESM-2 (650M) log-likelihood and negated ProteinMPNN negative log-likelihood, calibrated against the source before any performance was reported (Supplementary Methods 6.4.4). On the 296 held-out round-1 and round-2 enzymes, at a 43% activity base rate, COMPSS reached an AUC-ROC of 0.713 (95% CI 0.65–0.77). Pooling all 440 raises this to 0.774, but 144 of those are round-3 sequences the original authors selected with a filter closely related to COMPSS, making evaluation on them near-circular; they are excluded from inference. The composite does not beat its components everywhere: on the 139-sequence Table 1 subset ProteinMPNN alone reaches 0.765 against 0.747 (Supplementary Table S2).

**Table 1.** Characterised enzymes passing each family’s own HMM profile, at the e-value, bit score and coverage thresholds used to build that family’s training corpus, and the on-target set that survives to evaluation. Two filters apply in sequence: the profile screen, which excludes 88 of the 94 reviewed laccases (94%) and nothing in the other three families, and then exclusion of any sequence that is either present in that family’s training corpus or is the sequence the family’s HMM profile was built from. The PETase (V2) exclusion is of the second kind: its eighth in-profile enzyme is the family seed, which steered retrieval and so cannot support a generalisation claim. For the laccase and PETase (V3) families no source sequence is on record, both being re-tuned families, so only training-corpus presence could be checked there. **Evaluated** is the on-target *n* reported in Table S6. CCO is the carotenoid cleavage oxygenase family, of which CSO2 is a member. The laccase row is the reason an earlier measurement reported the opposite result.

| **Family** | **In profile** | **Excluded** | **Leaked** | **Evaluated** |
|---|---|---|---|---|
| CCO | 6 | 0 | 0 | 6 |
| Laccase | 6 | 88 | 1 | 5 |
| PETase (V2) | 8 | 0 | 1 | 7 |
| PETase (V3) | 8 | 0 | 3 | 5 |

### Compute and cost

The two-phase design (Figure 1) exists because the costs are lopsided: Phase 1 runs once per family and Phase 2 reuses its cached checkpoint and search result, so a warm request pays only for generation, filtering, folding and ranking (Supplementary Methods 6.5). Compute is not the dominant cost of a search: where workers read shards across a cloud-region boundary, data transfer cost about four times the compute. Run times are distributions: folding 96 candidates took 623–645 GPU-seconds for PETase (∼290 residues) but 31,140 for a laccase. Costs come from provider billing records and timings from the GPU functions’ own execution times, not from the platform’s internal records, which counted queue wait as compute.

### Platform implementation

A user meets the platform as a workbench (Figure 2A). An uploaded file is classified by format, and only the modules that can act on it are offered. Each is a guided sequence of steps that fixes the parameters, submits the job and polls it to completion, so a run is specified by a form rather than a script, and the settings a methods section would report are the ones it collects. Every run is written to the database with its inputs, parameters and outputs and appears in a run history (Figure 2B), exportable, comparable and searchable for duplicates; that record is what makes a number reported here traceable to the request that produced it.

**Figure 2.**
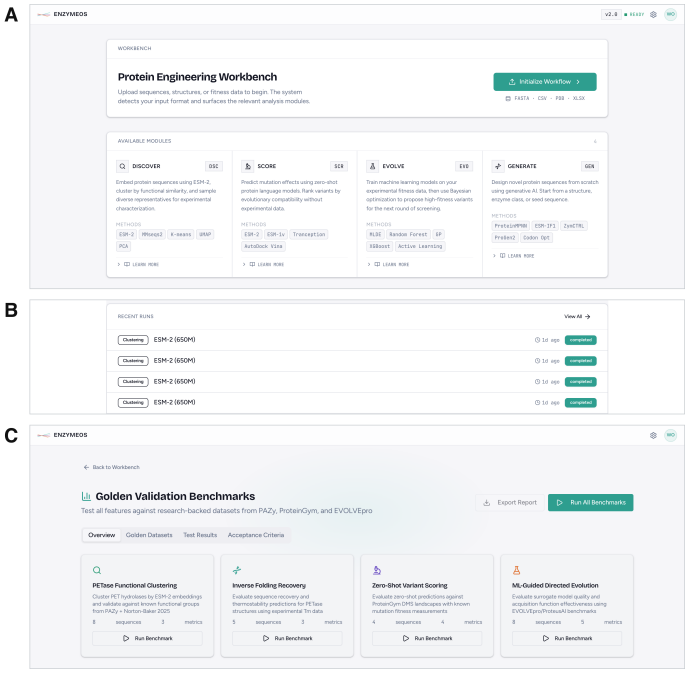
The EnzymeOS interface. (A) The workbench. An uploaded file is classified by format and the modules that can act on it are offered, each listing the methods it exposes: discovery (embedding, clustering and representative sampling), scoring (zero-shot variant effect prediction), evolution (surrogate models and active learning over measured fitness) and generation (inverse folding and autoregressive design). (B) Run history. Every run is stored with its inputs, parameters and outputs and is exportable, comparable and searchable for duplicates. (C) The in-application benchmark suite, which runs per-module acceptance checks against reference sets from PAZy, ProteinGym and EVOLVEpro and states the acceptance criterion for each. Panels are screenshots of the deployed platform. Alt text: Three screenshots of the EnzymeOS web application, stacked. Panel A, the workbench: a header inviting the upload of sequences, structures or fitness data in FASTA, CSV, PDB or XLSX format, above four module cards labelled Discover, Score, Evolve and Generate, each listing the methods it exposes. Panel B, a recent-runs table, one row per run, each showing the run type, the model used, how long ago it ran and a completed status. Panel C, the Golden Validation Benchmarks page, with tabs for overview, golden datasets, test results and acceptance criteria, and four benchmark cards covering functional clustering, inverse folding recovery, zero-shot variant scoring and machine-learning-guided directed evolution, each showing its sequence and metric counts and a button to run it.

Two properties matter for the results. The interface is a client of the API and holds no privileged path to compute, so nothing reported here depends on the interface being used. And model work is dispatched through a job layer that selects a compute backend per task at run time rather than at build time, falling back to the alternative provider when a queue is unavailable, which is how the profile search lane was moved to a different provider during preparation of this manuscript. The API surface, the release pipeline and the in-application benchmark suite (Figure 2C) are described in Supplementary Methods 6.6.

## Results

### Discovery Module

Retrieval was evaluated with a PET hydrolase case study, mining the Atlas with two HMM profiles: a 290-position family profile built from the literature [26, 27], and one retrieved from InterPro [28] using IsPETase [29] as the query, the route the platform takes when no profile is supplied. The literature-curated set (LCS) returned 56,961 sequences and the InterPro-derived set (IDS) 2,960,918; both were clustered at 70% identity and the top 1,000 representatives folded and characterised.

The two pools differ in structure but not in active site (Figure 3). Both peak near the 290-residue IsPETase length, the IDS with a secondary population near 700 residues that indicates multi-domain variants. Both fold with high local confidence: the LCS median pLDDT exceeds 80 and the IDS median sits just below it. Against the IsPETase reference fold the LCS reaches a median TM-score near 0.70 and the IDS near 0.50, so the broader profile explores wider conformational space while a substantial fraction keeps the canonical fold. Catalytic-triad retention, however, barely separates them: 86.3% of LCS structures against 83.2% of IDS.

**Figure 3.**
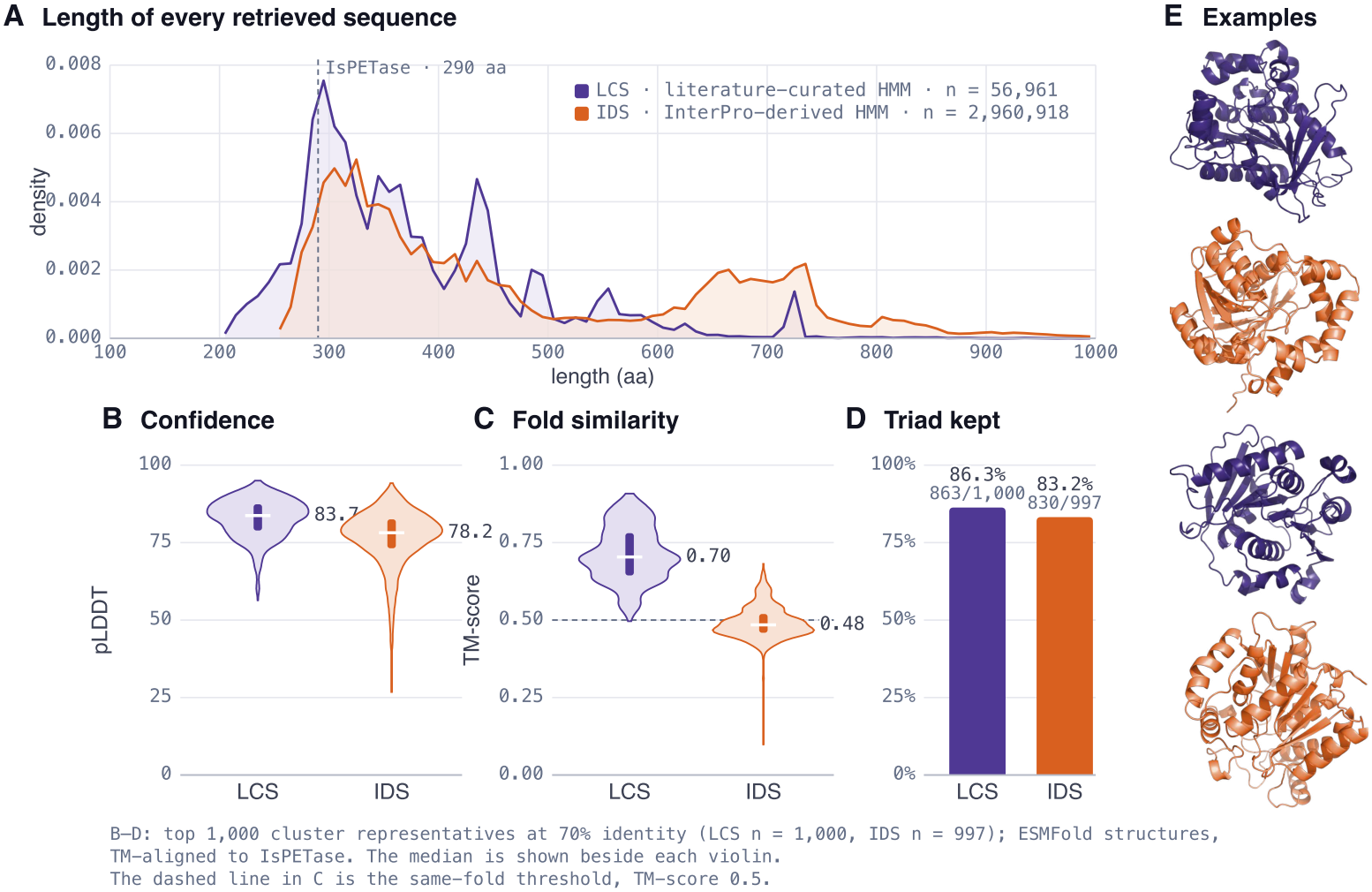
Structural and functional validation of PETase candidates mined from the CureCraft Atlas. (A) Sequence length distributions calculated using all sequences retrieved by the respective HMM profiles, shown relative to the IsPETase reference. For subsequent structural and functional analyses (B–D), sequences were clustered at 70% sequence identity and the top 1,000 representative clusters were selected for analysis. (B) Local backbone confidence of ESMFold-predicted structures, quantified by pLDDT scores. (C) Global structural similarity of the predicted candidate structures to the IsPETase reference fold, quantified by TM-score. (D) Functional-site conservation, showing the percentage of predicted structures retaining the canonical S-D-H catalytic triad. (E) Representative 3D structural models of discovered candidates, illustrating sequences retrieved using the literature-curated (LCS, indigo) and InterPro-derived (IDS, orange) HMM profiles. Panel A covers all retrieved sequences (LCS *n* = 56,961; IDS *n* = 2,960,918); panels B–D cover the top 1,000 cluster representatives, of which 1,000 LCS and 997 IDS representatives returned a structure and are included. Supplementary Figure S1 reports *n* = 999 for both sets because it is restricted to representatives carrying a CLEAN functional prediction, which is a different subset of the same 1,000 representatives from the one that folded. Alt text: Five-panel figure comparing PETase candidates retrieved by a literature-curated HMM profile, in indigo, and an InterPro-derived profile, in orange. Panel A, overlaid sequence length histograms, both peaking near the 290-residue IsPETase reference, with a secondary orange population near 700 residues. Panel B, pLDDT distributions, the indigo median above 80 and the orange median just below it. Panel C, TM-score distributions against the IsPETase reference fold. Panel D, bar chart of the percentage of structures retaining the serine, aspartate and histidine catalytic triad. Panel E, ribbon renderings of representative predicted structures from each set.

**Figure 4.**
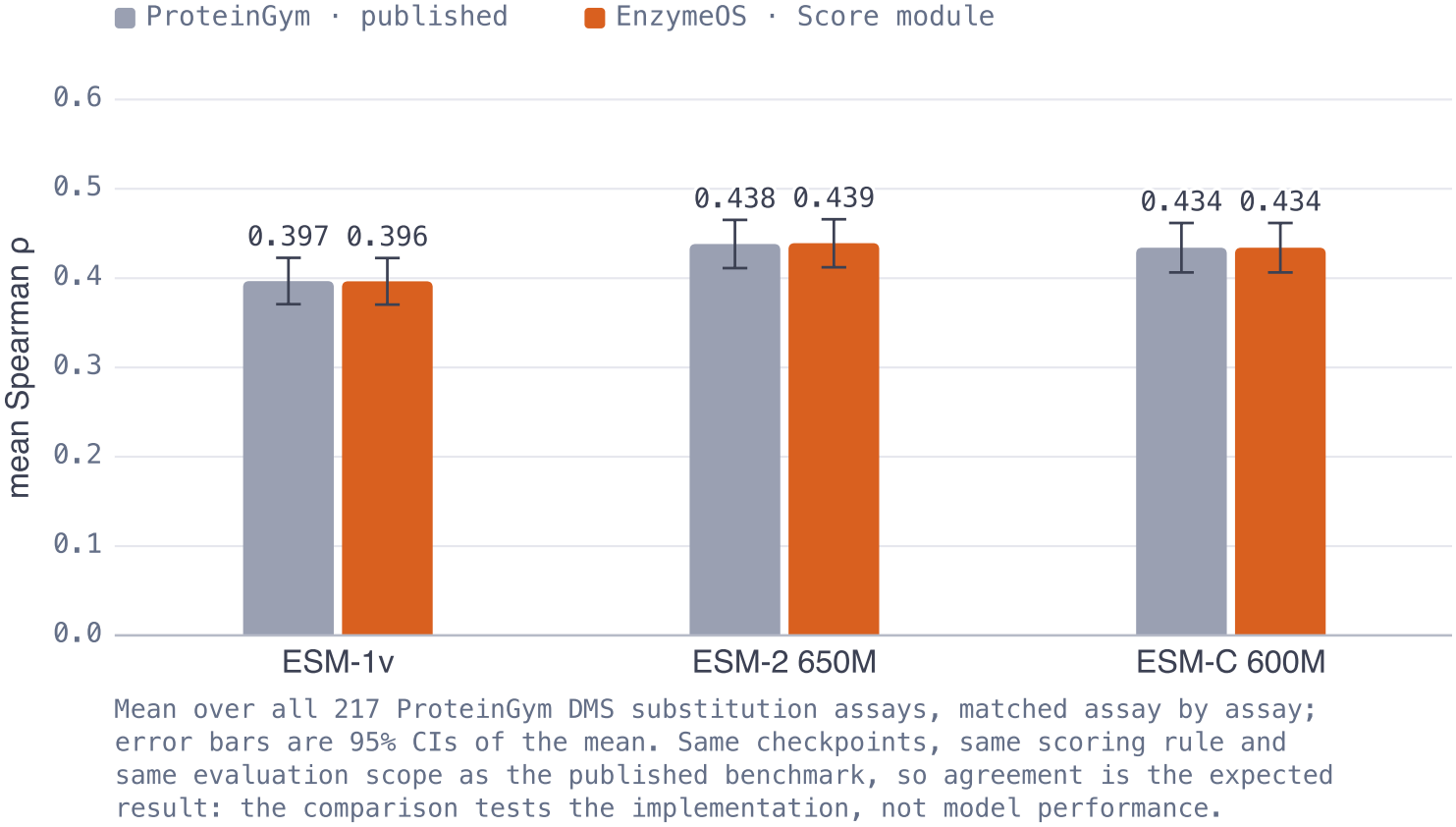
Zero-shot variant-effect scoring reproduces published ProteinGym values. Mean Spearman’s *ρ* over all 217 ProteinGym deep mutational scanning substitution assays, paired assay by assay, with 95% confidence intervals of the mean. The platform’s ensemble is excluded because it is not the same model as the reference entry: ours combines ESM-2 and ESM-1v, whereas ProteinGym’s averages five ESM-1v checkpoints. Means are shown here for compactness and hide the one regime where agreement breaks down; the per-assay picture, including the sixteen targets longer than the models’ context, is in Table S5. Alt text: Chart comparing mean Spearman’s rho on the 217 ProteinGym deep mutational scanning substitution assays for each scoring model, as computed by the platform and as published by ProteinGym, paired assay by assay. Each model carries a 95 per cent confidence interval of the mean. The paired values coincide for every model shown. The platform’s own ensemble is absent, because it combines ESM-2 and ESM-1v and so is not the model behind the reference entry.

Functional annotation is where the two profiles diverge sharply. Of the top representatives carrying a CLEAN prediction, the InterPro profile retrieved *no* sequences classified as the target, PET hydrolase (EC 3.1.1.101), while the literature profile returned 266 of 999, or 26.6% (Supplementary Figure S1). The same pattern holds for cutinases (EC 3.1.1.74), an alternative polyester-degrading subclass: 29 sequences against one. What the automated profile returned instead was general carboxylic ester hydrolases (EC 3.1.1.1) and off-target peptidases. Both profiles assign the vast majority of their hits to EC class 3, so the difference is entirely at sub-class resolution.

Retrieval yield across the Atlas and three subsets of it, at identical thresholds, is in Supplementary Results 6. No corpus independent of the Atlas was benchmarked, so this paper makes no claim about retrieval depth against outside databases.

The trade-off is between volume and precision, and it does not run the way the fold statistics alone suggest: the automated profile returns fifty times the sequences and maps far more structural variation, while the curated profile returns a pool closer to the target fold and, more decisively, one that contains the target function. A curated profile is therefore the right choice where downstream functional fidelity matters, and an automated one where the goal is mapping evolutionary diversity or building generative training corpora at scale. Retrieved pools are embedded, clustered and presented for exploration (Figure S5).

### Scoring Module

The scoring module was benchmarked against ProteinGym’s DMS substitution assays [30] at two scopes, three assays in depth and the full 217-assay sweep, each cell against the value published for the same checkpoint. Since the checkpoints, the scoring rule and the evaluation scope are those of the published benchmark, agreement is the expected outcome and its absence would indicate a defect. This tests the implementation, not the models.

In depth, the platform reproduces the published per-assay Spearman’s *ρ* to within 0.0005 in every cell across three assays and both ESM models (Table S4), over the full published variant set rather than a subset. A Tranception arm was run on one assay and is excluded: the platform’s provider executes Tranception without MSA retrieval while the published entry is the retrieval-augmented variant, so the close agreement between them (0.4752 against 0.475) is not a reproduction.

Across all 217 assays, re-scored through the module’s public API, the platform reproduces the published value to within 0.0005 for ESM-1v and ESM-2 (650M), the rounding precision of the published table, and to within 0.004 for ESM-C (600M), on the 201 assays whose target fits the models’ context. Agreement degrades on the 16 that exceed 1,022 residues: seven assay–model pairs across four proteins (KCNH2, SCN5A, BRCA2 and the HCV polyprotein) differ by more than 0.01, reaching 0.231 for ESM-2 (650M) on KCNH2, while ESM-C stays within 0.001 on all 16. Above that length both implementations window each masked position, and they build the window differently: the reference slices the tokenised full sequence, so interior windows carry no special token, whereas the platform re-tokenises each window, which carries its own.

To test whether that accounts for the discrepancies we rescored all four proteins from the published weights under both window rules, independently of the platform and of the reference pipeline (Supplementary Results 6). The window construction accounts for the deviation in full on one cell, ESM-1v on BRCA2. In the other six discrepant cells *neither* rule reproduces the published value, and since the same reimplementation recovers a published figure exactly on BRCA2, we report those six as unreconciled rather than as platform error.

The platform’s ensemble combines ESM-2 and ESM-1v, whereas the ProteinGym ESM-1v (ensemble) entry averages five ESM-1v checkpoints; being different models, the ensemble is excluded from the comparison.

### MLDE Benchmarking

We benchmarked the MLDE module across 18 datasets at two embeddings. Of the 36 dataset–embedding cells, six were saturated, every arm reaching a final-round hit rate of at least 0.99, and were excluded as providing no resolving power between methods (Supplementary Figure S2). The remaining 30 are in Figure 5. Configurations are compared on paired campaigns initialised with identical seeds, so each modelling choice is assessed within the same search trajectories.

**Figure 5.**
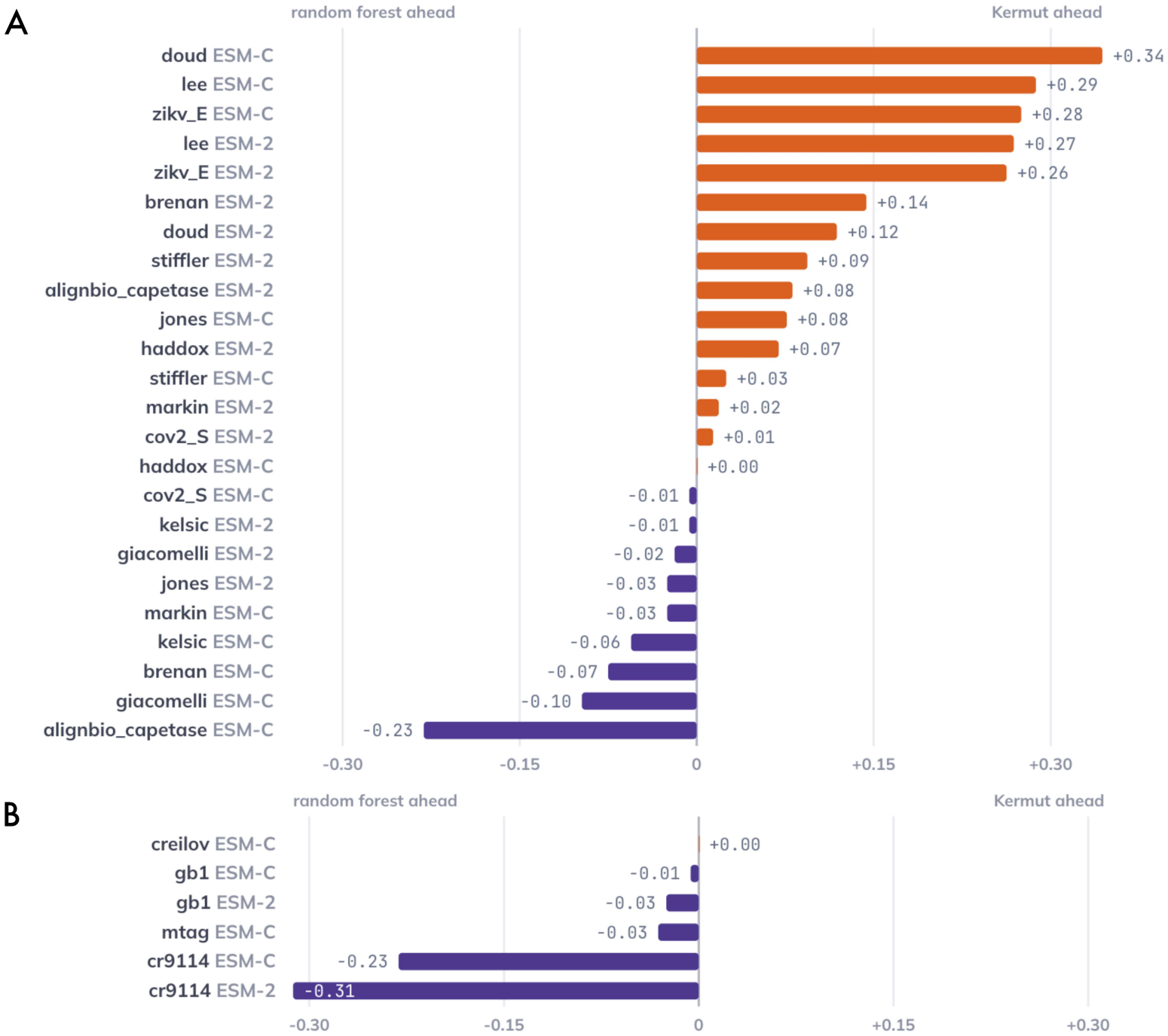
(A) Single-mutation libraries. Paired difference in final-round hit rate between Kermut and random forest under matched greedy acquisition, averaged over the campaigns shared by the two arms. Each bar represents one dataset and protein language model. (B) Combinatorial libraries, same comparison and same scale. Note how much of the effect sits on one dataset. Alt text: Two bar panels on a shared vertical scale, showing the paired difference in final-round hit rate between the Kermut and random forest surrogates under matched greedy acquisition. One bar per dataset and protein language model; bars above zero favour Kermut. Panel A, single-mutation libraries, where most bars sit above zero. Panel B, combinatorial libraries, where most bars sit below zero and one dataset carries the largest single bar.

The difference between surrogates depended on library design (Figure 5). Holding acquisition fixed at greedy, Kermut’s mean paired final-round hit-rate difference against random forest was +0.0641 across the 24 informative single-mutation cells (95% CI [+0.009, +0.121], 10,000 paired bootstrap resamples; Wilcoxon signed-rank *p* = 0.053), and reversed to −0.101 across the six informative combinatorial cells (95% CI [−0.204, −0.013]; *p* = 0.063). We report both statistics because they disagree: the bootstrap intervals exclude zero while neither signed-rank test reaches *α* = 0.05. With six combinatorial pairs the smallest attainable two-sided *p* is 0.031 and a six-point bootstrap resamples a coarse distribution, so neither is authoritative at this cell count. The reversal rests on consistency of sign across both acquisition policies, not on either test.

The combinatorial comparison rests on far fewer informative cells and is influenced strongly by the CR9114 landscape, which carries the largest Kermut deficit (−0.312 with ESM-2), so it is evidence against Kermut as a universal default for combinatorial libraries rather than an estimate of how large its disadvantage is.

Acquisition strategy and protein representation produced smaller and less consistent effects than surrogate selection, and neither embedding showed a systematic advantage (Supplementary Results 6).

We then compared EnzymeOS with the published EvolvePro reference, recomputing hit rates on a common 16-variant denominator because the reference evaluates a 17-variant slice; the correction raised the reference hit rate by 0.0115 on average, at most 0.0393. The reference ran with its own seeds, so this is an unpaired comparison. Two of the 36 reference runs could not be recomputed, because the per-round selections are not retained in the imported results; both are CR9114, at ESM-2 and ESM-C, and both keep the original harness value. That matters, because CR9114 carries the combinatorial comparison: substituting the partially resolved recomputations moves the overall difference from +0.0152 to +0.046 and reverses the combinatorial-only difference from −0.100 to +0.054. We report the harness values, since fewer than a fifth of the selections in those runs could be resolved, but the combinatorial reference comparison should be read as sensitive to two cells we could not verify. Across the 30 informative cells the best EnzymeOS configuration, Kermut with greedy acquisition, differed from the corrected reference by +0.0152 (*p* = 0.722; Supplementary Figure S3), which we read as comparable overall performance rather than superiority. The dominant modelling choice in this benchmark was therefore the surrogate itself.

### Design Module

We fine-tuned ProGen2-small (151M) on the PETase homologs retrieved by the literature-curated profile (Section 4.1). Fine-tuning converged over 10 epochs to a validation loss of 0.20 and perplexity 1.22 (Figure S6A). Out-of-distribution perplexity on held-out families fell from 1.54 to 1.47, reaching its minimum at epoch 8 and rising at epoch 9; we report the turn rather than the endpoint, since it marks the onset of overfitting to the target family.

From that checkpoint we generated 5,000 candidates at a sampling temperature of 0.5, favouring functional viability over exploratory divergence, and passed them through the quality-control cascade (Figure S6B). Heuristic filters, HMM profiling and BLAST validation reduced the pool to 1,766; identity filtering and clustering at 70% identity took it to the 96 that fill a plate, ranked by COMPSS [25].

The plate has high predicted structural integrity on average, at pLDDT 88.8 and pTM 0.87 (Figure S6C), but the averages hide its spread, because predicted confidence and catalytic-site conservation were recorded rather than used as gates in this run. Per-candidate pLDDT runs from 69.6 to 96.6 with 8 of the 96 below 80, and 78 of the 96 conserve all three catalytic triad residues at the structurally aligned positions. That check establishes residue identity at aligned positions and does not verify active-site geometry. Twenty-two candidates fall in the top-right quadrant of the COMPSS space (Figure S6D), the strongest combined signal for sequence likelihood and foldability.

### Fine-tuning and sequence likelihood

The design module rests on an assumption that is rarely tested: that fine-tuning a generative model on homologs mined from a metagenomic corpus makes real enzymes of that family more likely under the model. We measured it under the four-arm protocol in Supplementary Methods 6.2.2. Ratios are fine-tuned over base perplexity as a geometric mean, so a value under 1 means fine-tuning made the sequence more likely.

An earlier internal measurement found this hypothesis false. Two choices account for the difference, neither a change to the models: which enzymes are scored, since only 6 of 94 reviewed Swiss-Prot laccases pass their own family’s profile at the thresholds that built its training data (Table 1), and the text format they are scored in, which reverses the sign of the positive control on three of four families (Supplementary Results 6). Both formats are reported throughout, with the direction-marker format primary because it is fair to both arms rather than friendlier: it makes the near-target result worse.

On enzymes screened into a family’s own profile, perplexity improves in every family measured (Table S6): 4.47-fold on CCO with 6 of 6 improving, and 5.13-fold on the V3 PETase family with 5 of 5. It is 3.13-fold on the V2 PETase family on 7 of 7, but that checkpoint failed its own control, so we exclude it from any claim conditioned on the control. On laccase the point estimate is 1.20-fold and we do not treat it as an effect: 2 of 5 sequences improve and the interval spans unity, 0.44 to 1.59. The same checkpoints degrade on enzymes outside the profile, by 1.45-fold on laccase across all 88. Both statements describe the same model.

One family shows the full predicted pattern. The PETase family prepared from Atlas V3, with 56,961 training sequences against 29,188 for the earlier re-tune, is the only one where the control passes (0.799), every on-target enzyme improves (5.13-fold) and near-target cutinases degrade (2.692). Laccase satisfies a weaker reading, with only 2 of its 5 on-target enzymes improving.

The V2 PETase family is why we do not present this as a clean positive: that checkpoint got worse on its own held-out corpus, at 1.887, while its literature enzymes improved 3.13-fold, because the two sets occupy disjoint identity bands that overlap on the larger V3 corpus. That is the most direct evidence we have that the earlier negative results were about corpus coverage rather than the hypothesis, and we stop short of calling it causal because the paired baseline that would test it fails preflight (Supplementary Results 6).

Specificity is family-dependent: under the V2 PETase checkpoint near-target cutinases collapse by 9.85-fold, while under CCO they *improve* by 2.83-fold, as much as the on-target enzymes do (Supplementary Results 6). A single pooled figure across twenty families would describe none of these cases, which is why we report per family and did not extend the sweep.

### Limitations of the fine-tuning evaluation

The on-target sets contain 5 to 8 sequences after profile screening and leakage exclusion. They are small because the screening is strict, and a small honest set is preferable to a large contaminated one, but they are small. Those enzymes also sit closer to the family seed than any held-out corpus sequence does, so where a family has a stored seed, learning the family and improving the seed’s neighbourhood cannot be separated on this evidence. Breaking that confound needs families with a large characterised literature spanning a range of identity to the seed, and none of the platform’s current families provide one.

One methodological point travels further than the result. A positive control drawn from the training distribution separates “the claim is false” from “the evaluation set was wrong”. Without one, a model that learned nothing and a model that learned something other than the enzymes being scored produce the same negative number. That is what happened in our first measurement, and it is why the control is reported alongside every family above.

## Discussion

EnzymeOS was built to close a gap that is organisational rather than algorithmic: the individual modelling tools for enzyme engineering are strong, but assembling them into a working campaign is still done by hand, per laboratory and per project. The results above establish that each module reproduces or extends an externally published result, and that the modules compose into one automated pipeline from metagenomic retrieval to a ranked, plate-ready candidate set.

### Relation to existing platforms

Several web platforms now streamline computational protein engineering, but most cover isolated steps of the design cycle (Table 2). ProteusAI [31] and evedesign [32] integrate structure-based design for properties such as stability, but offer no family-specific pLM fine-tuning and no built-in curated corpus. PythiaStudio [33] predicts mutational effects end to end but is restricted to point mutations on known scaffolds. CRADLE-1 [34] adds unsupervised evotuning and lab-in-the-loop preference learning, but depends on template sequences and so does not perform unconstrained *de novo* generation. VenusFactory2 [35] is a self-evolving multi-agent architecture driven by natural language; its trainable pLM library covers encoder and encoder-decoder backbones but not autoregressive decoders, so family-conditioned generation is out of scope, and it searches public sequence collections rather than one deduplicated corpus at the Atlas’s scale.

**Table 2.**
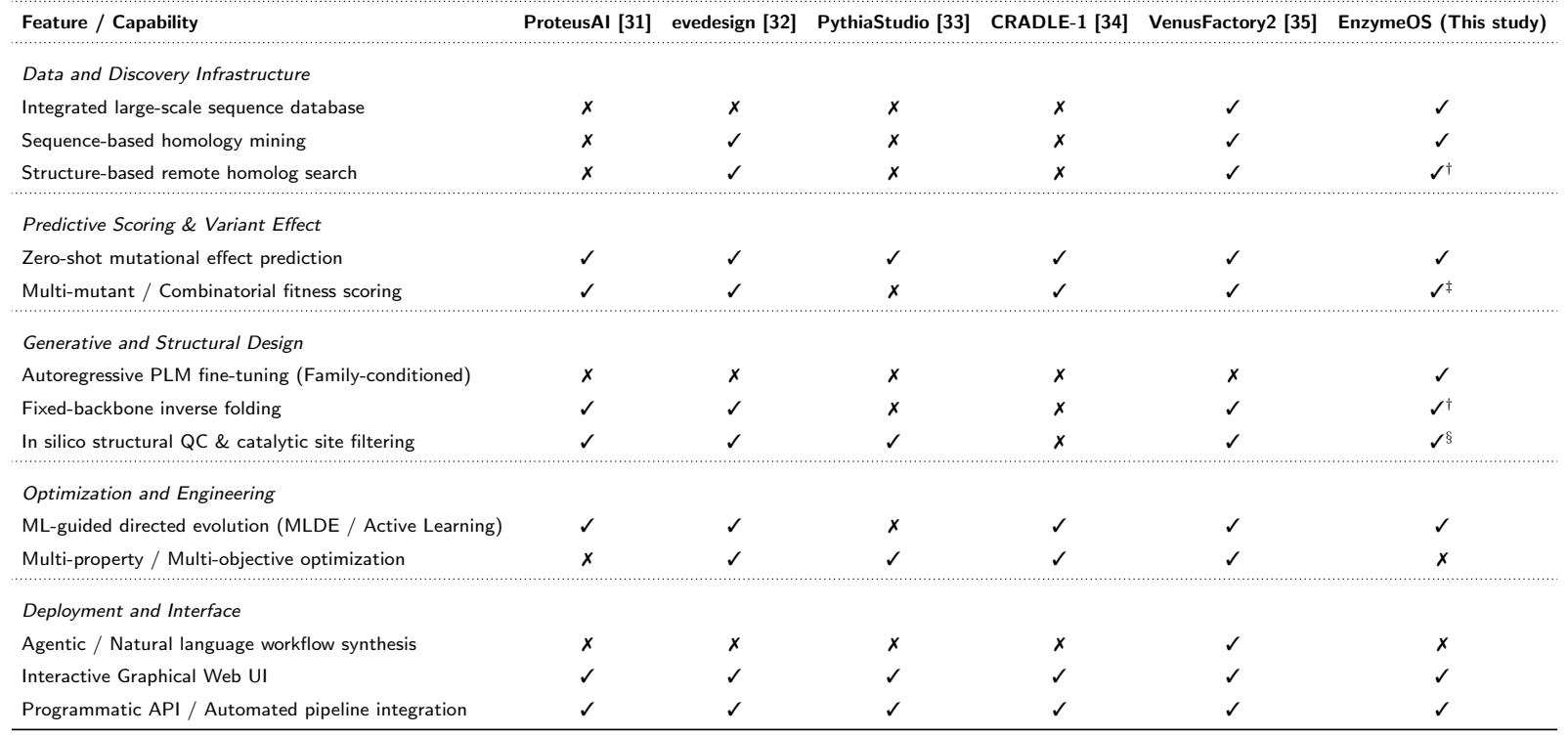
Comparison of protein engineering platforms and their capabilities. Marks for other platforms are taken from their publications. Four EnzymeOS marks are qualified, because a tick here means the capability is present and not that this paper reports a result from it. † implemented and available in the platform, but not evaluated in this work: no Foldseek retrieval result and no inverse-folding design result is reported, and ProteinMPNN appears in these results only as a scoring component of COMPSS. ‡ multi-site variants are scored as the additive sum of the independent per-position deltas; the module does not model epistatic interactions between mutated positions (Section 2.2). § predicted confidence and catalytic-residue conservation are computed and recorded for every candidate, but in the design run reported here they annotate candidates rather than filter them (Section 6.2.1).

### What the module results establish together

The three module benchmarks answer different questions. Reproduction establishes that an implementation is faithful and nothing more: returning published ProteinGym values to within their published resolution means that when the platform reports a correlation, it means what the literature means by it. Ranking carries modest signal, an AUC-ROC of 0.713 supporting triage rather than selection. And family fine-tuning helps when the mined corpus covers the target and not otherwise, which is why the one family whose corpus does not is reported as contradictory rather than averaged into a sweep.

### A negative result worth stating

The MLDE benchmark was expected to identify a better surrogate. It did not. Holding acquisition fixed, the Gaussian-process surrogate beats the random forest on single-mutation libraries and loses on combinatorial ones, under both acquisition policies tested. Neither contrast reaches conventional significance at the available cell counts; what the data supports is the direction and consistency of the reversal, not its magnitude. The consequence is that a platform should not ship a single default surrogate. This benchmark would have chosen the wrong one for half the library designs a user might bring, and a pooled average across library types would have hidden that.

### Limitations

#### No experimental characterisation

Every result here is computational. The COMPSS benchmark is the closest link to measured activity, and it ranks previously assayed enzymes rather than candidates the platform produced. A PETase generated by the same family-specific fine-tuning approach has since been expressed and assayed, and hydrolyses polymeric PET with activity comparable to wild-type IsPETase [36]; that work reports the bench evidence this paper does not, and the two should be read together.

#### The catalytic-site check reports residue identity, not geometry

A candidate counts as site-conserved when it carries the reference residue at each structurally aligned catalytic position. Geometry is measured and reported per candidate but does not enter that annotation, so a candidate with conserved residues implausibly arranged in space is still annotated as conserved. The geometry columns are the means of noticing.

#### Corpus provenance is asymmetric

The current corpus is archived, counted and searchable. The orchestration scripts for the earlier build were not retained, so that build is documented rather than reproducible, and we report only the current one.

**Family preparation has a data floor** of order a hundred family sequences. For rare classes the pipeline still returns output, falling back toward base-model generation, so quality tracks the available training data rather than failing visibly.

**The novelty threshold is fixed** at below 75% identity to known natural sequences and is not configurable per request, so the platform is the wrong tool for producing close variants of a known scaffold.

#### Zero-shot scores are not kinetic predictions

They reflect evolutionary plausibility, and their agreement with experiment varies widely across proteins. They are intended for ranking and triage, not for predicting kinetic parameters.

#### Benchmark scope

The MLDE comparisons rest on 30 informative dataset–embedding cells, six of them combinatorial, so that conclusion comes from few landscapes and is influenced strongly by one. The zero-shot reproduction covers three assays in depth and a wider sweep in breadth, and the two do not cover the same model set.

**The platform is in closed beta** and has not been evaluated under sustained multi-user load. Access can be provided to editors and reviewers on request.

## Conclusion

EnzymeOS carries enzyme engineering from corpus retrieval through generative design to candidate triage, and its role in that chain is to filter: here it reduced 5,000 generated sequences to the 96 a plate holds, with the yield of each stage and the structural and catalytic-site record of what survived it reported rather than asserted.

The scoring module reproduces published zero-shot values to within 0.0005 on the 201 assays that fit the models’ context window, with the 16 that exceed it tabulated separately. Profile retrieval returns about two and a half times the filtered hits of its largest single source, which measures the marginal yield of the merge rather than depth against an independent database. Composite ranking reaches an AUC-ROC of 0.713 on held-out enzymes, which supports triage rather than selection. Fine-tuning on mined homologs makes target-family enzymes three to five times more likely where the corpus covers them, and fails coherently where it does not. And the better surrogate for active learning depends on library design.

The candidates this platform ranks into a plate have not been expressed or assayed, and the active-learning loop has been evaluated on published landscapes rather than closed against new measurements.

Testing a ranked plate at the bench is the step that would turn the filter’s measured selectivity into a measured hit rate.

## Supplementary information

This article is accompanied by supplementary material: Supplementary Figures S1–S4, Supplementary Tables S1–S3 and Supplementary Note S1.

## Acknowledgements

We thank the CureCraft research team for discussion and review during the preparation of this manuscript. AI-based tools were used to correct and edit written text, to assist with writing analysis and benchmarking code, and to check the manuscript for internal inconsistencies. All content, results and numbers were verified by the authors, who take full responsibility for them. Supplementary Note 6.6 documents this use in the detail the ISCB acceptable-use policy for large language models requires.

## Declarations

### Ethics approval and consent to participate

Not applicable.

### Consent for publication

Not applicable.

### Data availability

Every benchmark dataset used in this study is public, and each is named with its source below.

**Variant-effect benchmarks** were drawn from ProteinGym [30] (https://proteingym.org), using the deep mutational scanning substitution release. **Candidate-ranking validation** used the dataset deposited with COMPSS [25]. **Single-mutant landscapes** were taken from the dataset collection released with EvolvePro [6] (https://github.com/mat10d/EvolvePro). We ran their label files unmodified and do not redistribute them; the one adjustment made here, a +19 mutation numbering offset on `markin`, is applied in our own analysis code rather than in the data, and that code is released with this paper. **Multi-mutant landscapes** were taken from CombinGYM (https://www.combingym.org, released under the MIT licence) and from the AlignBio CaPETase dataset [37], with individual assays cited in Section 2.3. The CombinGYM raw data are not redistributed here; they are public at the address above. The EvolvePro collection is released under a licence that does not permit redistribution, so neither their label files nor our binarised derivatives of them for `cr9114`, `creilov`, `gb1`, `mtag` and `sacas9` are deposited here. Because the conversion from the published spreadsheets affects every downstream number, the activity thresholds and the `markin` numbering offset are stated in the released analysis code rather than baked into data, so a reader who obtains the originals under EvolvePro’s terms can reconstruct the processed files exactly. The CaPETase activity file described in Section 2.3 was constructed for this work from a CC BY 4.0 deposit and is released here. Each deposited file is published with its SHA-256 checksum. **Evaluation sets for the fine-tuning experiments** were derived from reviewed UniProtKB entries using the Enzyme Commission queries given in Section 2.

**The CureCraft Atlas** is assembled from public sources under mixed terms: Logan v1.1 and Logan-50 [38] under the AWS Open Data terms, OMG [39] under CC BY-SA 4.0, MGnify [40] and the DeepClust-filtered corpus [41] under CC BY 4.0, and the metagenome-assembled genome collection described in Section 6.1.1, whose upstream terms we are still confirming and which is therefore excluded from any redistribution. The corpus itself is not redistributed with this paper; its per-source composition, sequence counts and licence terms are given in Section 6.1.1.

The processed datasets described above, the analysis code and the per-run benchmark outputs supporting each reported figure and table are deposited at Zenodo under doi `10.5281/zenodo.25051934`, with the data released under CC BY 4.0 and the code under the MIT licence. Each file carries its SHA-256 checksum in the deposit manifest.

### Materials availability

Not applicable.

### Code availability

We release the benchmark harnesses, the committed result snapshots, and the analysis code that regenerates every reported figure and value, so that the numbers in this paper can be checked independently. Specifically: the zero-shot scoring and evaluation scripts behind the ProteinGym results; the machine-learning-guided directed evolution snapshot together with the builder that regenerates every reported value, contrast and figure from it, and the processed multi-mutant label sets that snapshot was computed from; the per-candidate design-module record for the generated library reported in Section 4.4, including structural confidence and catalytic-site annotations; and the paired perplexity results for every family and arm. These depend only on publicly available models and datasets. The EvolvePro reference arm was reproduced using the authors’ own published repository (https://github.com/mat10d/EvolvePro) rather than a reimplementation, so the comparison in Section 4.3 is against their code as released.

The EnzymeOS platform itself is a proprietary integrated system and its source is not publicly released. It runs at https://enzymeos.curecraft.co and is in closed beta. **Accounts can be provided to editors and reviewers on request for the purpose of evaluating this manuscript**, so that any result reported here can be reproduced in the environment that produced it; requests should be addressed to the corresponding author.

### Author contribution

W.O. designed and implemented the platform, ran the discovery, generation and fine-tuning experiments, produced the figures, and drafted the manuscript. Ö.F.K. implemented the machine-learning-guided directed evolution module and the candidate ranking, ran those benchmarks and wrote the corresponding methods and results. İ.G. implemented the scoring module, ran the zero-shot variant-effect benchmark and wrote the corresponding methods and results. İ.Ç.K. and M.T.K. directed the scientific programme, supervised the work and reviewed the manuscript. All authors read and approved the final version.

### Declaration of generative AI and AI-assisted technologies in the manuscript preparation process

During the preparation of this manuscript, the authors utilized various generative AI tools to refine grammar, enhance academic language, and improve overall readability. Following the use of these tools, the authors carefully reviewed and revised the manuscript as appropriate and assumed full responsibility for the final published content.

## References

1. Rives A, Meier J, Sercu T, Goyal S, Lin Z, Liu J, et al. Biological structure and function emerge from scaling unsupervised learning to 250 million protein sequences. Proceedings of the national academy of sciences. 2021;118(15):e2016239118.

2. Meier J, Rao R, Verkuil R, Liu J, Sercu T, Rives A. Language models enable zero-shot prediction of the effects of mutations on protein function. Advances in neural information processing systems. 2021;34:29287–29303.

3. Lin Z, Akin H, Rao R, Hie B, Zhu Z, Lu W, et al. Evolutionary-scale prediction of atomic-level protein structure with a language model. Science. 2023;379(6637):1123–1130.

4. Candido S, Hayes T, Derry A, Rao R, Lin Z, Verkuil R, et al. Language modeling materializes a world model of protein biology. bioRxiv. 2026;Preprint.

5. Hie BL, Shanker VR, Xu D, Bruun TU, Weidenbacher PA, Tang S, et al. Efficient evolution of human antibodies from general protein language models. Nature biotechnology. 2024;42(2):275–283.

6. Jiang K, Yan Z, Di Bernardo M, Sgrizzi SR, Villiger L, Kayabolen A, et al. Rapid in silico directed evolution by a protein language model with EVOLVEpro. Science. 2025;387(6732):eadr6006.

7. Madani A, Krause B, Greene ER, Subramanian S, Mohr BP, Holton JM, et al. Large language models generate functional protein sequences across diverse families. Nature biotechnology. 2023;41(8):1099–1106.

8. Nijkamp E, Ruffolo JA, Weinstein EN, Naik N, Madani A. Progen2: exploring the boundaries of protein language models. Cell systems. 2023;14(11):968–978.

9. Munsamy G, Illanes-Vicioso R, Funcillo S, Nakou IT, Lindner S, Ayres G, et al. Conditional language models enable the efficient design of proficient enzymes. bioRxiv. 2024;Preprint.

10. Dauparas J, Anishchenko I, Bennett N, Bai H, Ragotte RJ, Milles LF, et al. Robust deep learning–based protein sequence design using ProteinMPNN. Science. 2022;378(6615):49–56.

11. Hsu C, Verkuil R, Liu J, Lin Z, Hie B, Sercu T, et al. Learning inverse folding from millions of predicted structures. In: International conference on machine learning. PMLR; 2022. p. 8946–8970.

12. Ruffolo JA, Nayfach S, Gallagher J, Bhatnagar A, Beazer J, Hussain R, et al. Design of highly functional genome editors by modelling CRISPR–Cas sequences. Nature. 2025;645(8080):518–525.

13. Yeh AHW, Norn C, Kipnis Y, Tischer D, Pellock SJ, Evans D, et al. De novo design of luciferases using deep learning. Nature. 2023;614(7949):774–780.

14. Eddy SR. Accelerated profile HMM searches. PLoS computational biology. 2011;7(10):e1002195.

15. Fu L, Niu B, Zhu Z, Wu S, Li W. CD-HIT: accelerated for clustering the next-generation sequencing data. Bioinformatics. 2012;28(23):3150–3152.

16. Yu T, Cui H, Li JC, Luo Y, Jiang G, Zhao H. Enzyme function prediction using contrastive learning. Science. 2023;379(6639):1358–1363.

17. Zhang Y, Skolnick J. TM-align: a protein structure alignment algorithm based on the TM-score. Nucleic acids research. 2005;33(7):2302–2309.

18. Van Kempen M, Kim SS, Tumescheit C, Mirdita M, Lee J, Gilchrist CL, et al. Fast and accurate protein structure search with Foldseek. Nature biotechnology. 2024;42(2):243–246.

19. Berman HM, Battistuz T, Bhat TN, Bluhm WF, Bourne PE, Burkhardt K, et al. The protein data bank. Biological Crystallography. 2002;58(6):899–907.

20. Jumper J, Evans R, Pritzel A, Green T, Figurnov M, Ronneberger O, et al. Highly accurate protein structure prediction with AlphaFold. nature. 2021;596(7873):583–589.

21. Groth PM, Kerrn MH, Olsen L, Salomon J, Boomsma W. Kermut: Composite kernel regression for protein variant effects. Advances in Neural Information Processing Systems. 2024;37:29514–29565.

22. Di Tommaso P, Chatzou M, Floden EW, Barja PP, Palumbo E, Notredame C. Nextflow enables reproducible computational workflows. Nature Biotechnology. 2017;35(4):316–319. 10.1038/nbt.3820.

23. Steinegger M, Söding J. MMseqs2 enables sensitive protein sequence searching for the analysis of massive data sets. Nature biotechnology. 2017;35(11):1026–1028.

24. Savojardo C, Martelli PL, Fariselli P, Casadio R. DeepSig: deep learning improves signal peptide detection in proteins. Bioinformatics. 2018;34(10):1690–1696.

25. Johnson SR, Fu X, Viknander S, Goldin C, Monaco S, Zelezniak A, et al. Computational scoring and experimental evaluation of enzymes generated by neural networks. bioRxiv. 2023;Preprint.

26. Buchholz PCF.: [dataset] Profile hidden Markov model for PETase homologues. DaRUS. Available from: 10.18419/DARUS-2055.

27. Erickson E, Gado JE, Avilán L, Bratti F, Brizendine RK, Cox PA, et al. Sourcing thermotolerant poly (ethylene terephthalate) hydrolase scaffolds from natural diversity. Nature Communications. 2022;13(1):7850.

28. Blum M, Andreeva A, Florentino LC, Chuguransky SR, Grego T, Hobbs E, et al. InterPro: the protein sequence classification resource in 2025. Nucleic acids research. 2025;53(D1):D444– D456.

29. Yoshida S, Hiraga K, Takehana T, Taniguchi I, Yamaji H, Maeda Y, et al. A bacterium that degrades and assimilates poly (ethylene terephthalate). Science. 2016;351(6278):1196–1199.

30. Notin P, Kollasch A, Ritter D, van Niekerk L, Paul S, Spinner H, et al. ProteinGym: Large-Scale Benchmarks for Protein Fitness Prediction and Design. In: Oh A, Naumann T, Globerson A, Saenko K, Hardt M, Levine S, editors. Advances in Neural Information Processing Systems. vol. 36. Curran Associates, Inc.; 2023. p. 64331–64379. Available from: https://proceedings.neurips.cc/paper_files/paper/2023/file/cac723e5ff29f65e3fcbb0739ae91bee-Paper-Datasets_and_Benchmarks.pdf.

31. Funk J, Machado L, Bradley SA, Napiorkowska M, Gallegos-Dextre R, Pashkova L, et al. ProteusAI: an open-source and user-friendly platform for machine learning-guided protein design and engineering. bioRxiv. 2024;Preprint.

32. Hopf TA, Gazizov A, Garcia Busto S, Eschbach E, Lee S, Mirdita M, et al. evedesign: accessible biosequence design with a unified framework. bioRxiv. 2026;Preprint.

33. Sun J, Shi K, Li H, Cui Y, Wang L, Wu B. PythiaStudio: a one-stop protein engineering platform powered by Pythia model suite. Nucleic Acids Research. 2026;p. gkag408.

34. Bixby E, Brunner G, Danciu D, Dela Rosa R, Deutschmann N, Ferragu C, et al. What comes after de novo? Automated lead optimization of proteins with CRADLE-1. bioRxiv. 2026;Preprint.

35. Tan Y, Zhang L, Li M, Yu Y, Zhong B, Zhou B, et al. Self-evolving AI agents for protein discovery and directed evolution. arXiv preprint arXiv:260327303. 2026;.

36. KolçakÖ F, Ashley B, Erol İ, Koçyiğit MT, Kurt İ Ç . Family-Specific Protein Language Model Fine-Tuning Enables the Generation of Functional PET-Degrading Enzymes. bioRxiv. 2026;Preprint. 10.64898/2026.12.01.769756.

37. Desai BJ, Spinner A, Estell DA, Armer C, Paul S, El Nesr G, et al.: [dataset] Development & Assessment of Assays Capable of Data Generation for Training and Benchmarking Models for PET Hydrolase Engineering. Zenodo. Available from: 10.5281/zenodo.19832225.

38. Chikhi R, Lemane T, Loll-Krippleber R, Montoliu-Nerin M, Raffestin B, Camargo AP, et al. Logan: planetary-scale genome assembly surveys life’s diversity. bioRxiv. 2024;Preprint. 10.1101/2024.07.30.605881.

39. Cornman A, West-Roberts J, Camargo AP, Roux S, Beracochea M, Mirdita M, et al. The OMG dataset: An Open MetaGenomic corpus for mixed-modality genomic language modeling. bioRxiv. 2024;Preprint. 10.1101/2024.08.14.607850.

40. Richardson L, Allen B, Baldi G, Beracochea M, Bileschi ML, Burdett T, et al. MGnify: the microbiome sequence data analysis resource in 2023. Nucleic Acids Research. 2023;51(D1):D753–D759. 10.1093/nar/gkac1080.

41. Buchfink BJ, Barbé É, Ashkenazy H, Reuter K, Kennedy JA, Drost HG. Clustering the protein universe of life using DIAMOND DeepClust. Nature Methods. 2026;23(4):724–727. 10.1038/s41592-026-03030-z.

42. Camacho C, Coulouris G, Avagyan V, Ma N, Papadopoulos J, Bealer K, et al. BLAST+: architecture and applications. BMC bioinformatics. 2009;10(1):421.

43. Chen Y, Fu L, Lu X, Li W, Gao Y, Wang Y, et al. CombinGym: a benchmark platform for machine learning-assisted design of combinatorial protein variants. bioRxiv. 2026;Preprint.

