## Supplementary Notes, Figures and Tables for "Accelerating Enzyme Engineering with EnzymeOS: A Unified AI-Native Platform"

### Supplementary Figures

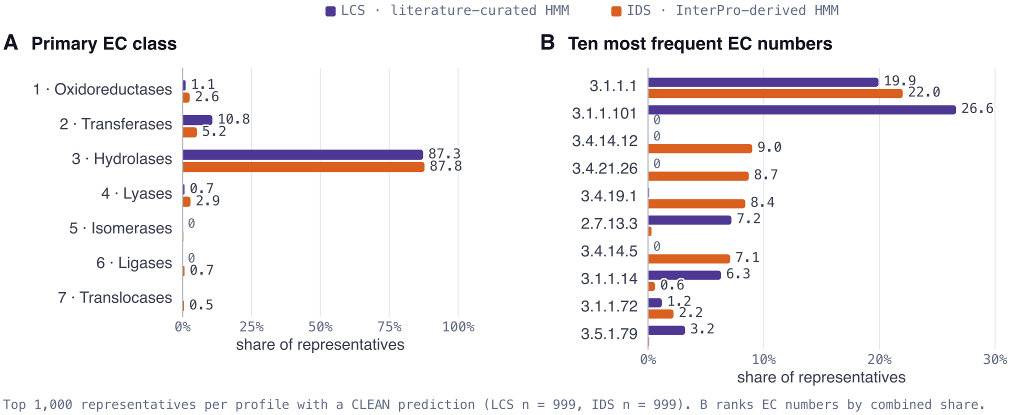


**Figure S1** Comparative functional classification of the top 1,000 representative cluster sequences. (A) Relative proportional distribution of primary Enzyme Commission (EC) classes predicted for the representative sequences from the automated InterPro profile (IDS, orange) and the literature-curated HMM (LCS, indigo); Of the top 1,000 cluster representatives in each set, $n = 999$ carry a CLEAN prediction and are included here; the structural panels of Figure 3 use a different subset of the same representatives, namely the ones that returned a structure. Both retrieval methods demonstrate a dominant, overarching enrichment for Class 3 (Hydrolases). (B) Quantification of the top ten specific predicted EC sub-classes as a percentage of their respective representative pools. The literature-curated profile highly enriches for targeted PET hydrolases (EC 3.1.1.101), whereas the automated profile entirely lacks this specific classification, defaulting to general esterases (EC 3.1.1.1) and off-target peptidases.

Alt text: Two panels comparing predicted enzyme function for the top 1,000 cluster representatives from each retrieval profile, with the InterPro-derived set in orange and the literature-curated set in indigo. Panel A, the proportional split across the primary Enzyme Commission classes, with class 3, the hydrolases, dominant in both sets. Panel B, a bar chart of the ten most frequent predicted EC sub-classes as a percentage of each pool. The literature-curated profile carries a large PET hydrolase bar, EC 3.1.1.101, which is absent from the automated profile; the automated profile's largest bars are general esterases, EC 3.1.1.1, and off-target peptidases.

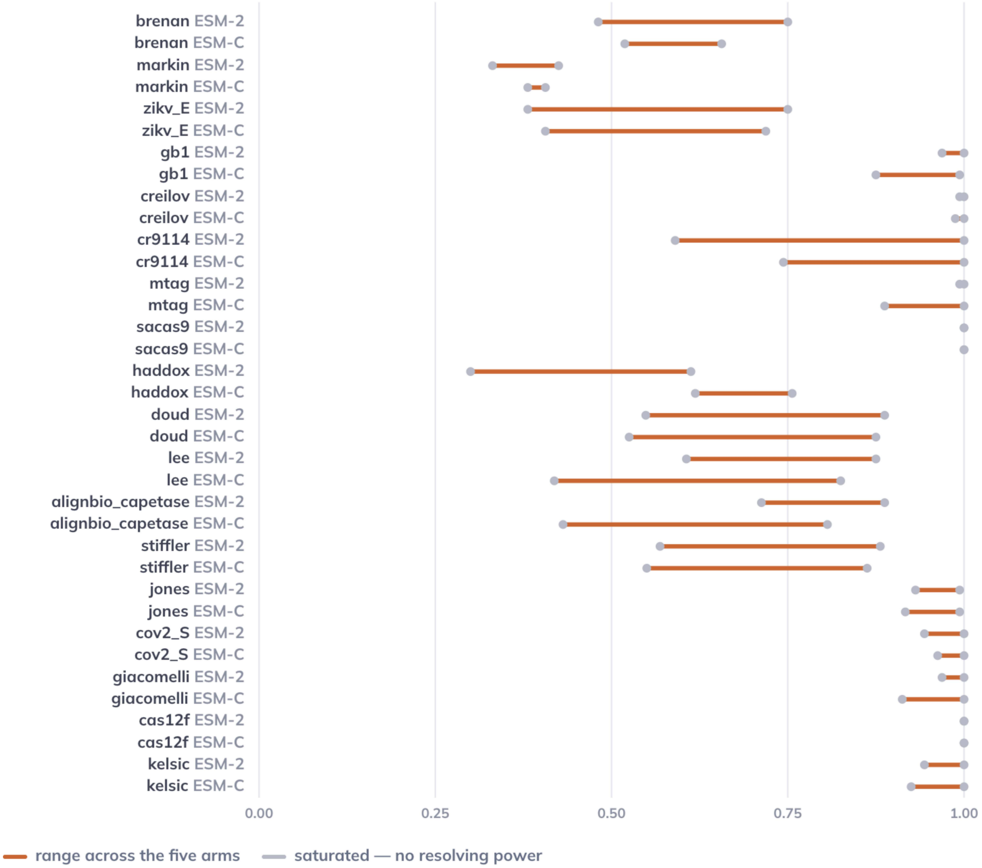


**Figure S2** The lowest and highest final-round hit rate among the five arms, for each dataset and language model, ordered by how rare active variants are in the space. Where the bar collapses to a point the configuration cannot matter; where it is wide, it is the only thing that matters.

Alt text: Range plot with one horizontal bar per dataset and protein language model, ordered by how rare active variants are in that space. Each bar spans the lowest to the highest final-round hit rate among the five arms. Bars collapse to a point for the saturated spaces at one end of the ordering and widen as active variants become rarer.

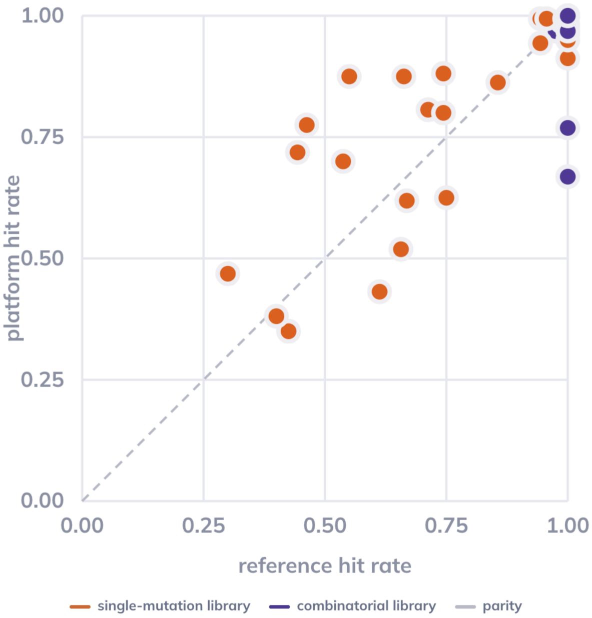


**Figure S3** Comparison of EnzymeOS and the corrected EvolvePro reference across the 30 informative dataset–embedding cells. Each point represents one dataset and protein language model, with platform hit rate plotted against the corrected reference hit rate. The dashed diagonal indicates parity. Points above the line favor EnzymeOS, whereas points below the line favor the reference. Colors indicate library design. The cluster near the upper-right corner corresponds to near-saturated cells, where both methods approach ceiling performance.

Alt text: Scatter plot of EnzymeOS final-round hit rate on the vertical axis against the corrected EvolvePro reference hit rate on the horizontal axis, one point per dataset and protein language model across the 30 informative cells. Point colour distinguishes single-mutation from combinatorial libraries. A dashed diagonal marks parity; points above it favour EnzymeOS and points below it favour the reference. Points fall on both sides, and a cluster sits in the upper-right corner where both methods approach the ceiling.

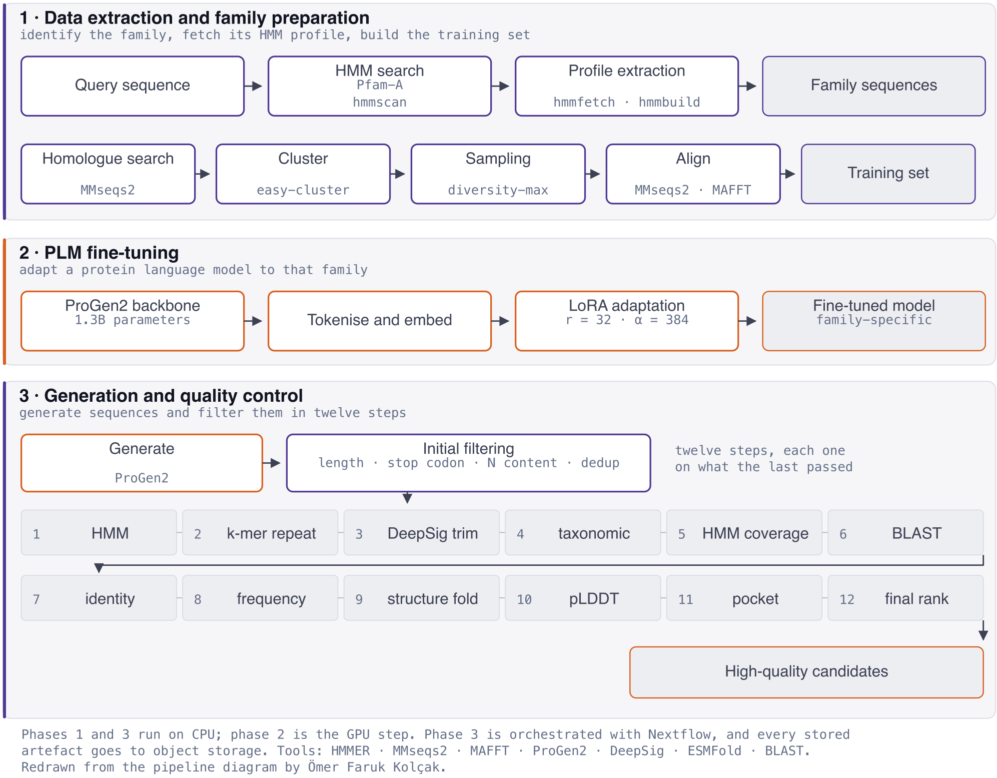


**Figure S4** The pipeline is orchestrated via Nextflow [22] across three primary phases. **(1)** First, a reference HMM profile is obtained for the target family, either supplied by the user or built with `hmmbuild` from a set of family sequences, and used to retrieve, cluster and sample homologous natural sequences from the Atlas, generating a curated training dataset. **(2)** Next, this family-specific corpus is used to adapt a ProGen2 language model. **(3)** Finally, the fine-tuned PLM generates novel candidate sequences that are systematically triaged through a comprehensive quality control and structural filtering pipeline, resulting in a final ranked cohort of candidates carrying their structural and catalytic-site annotations.

Alt text: Flow diagram of the Nextflow-orchestrated fine-tuning pipeline in three numbered phases. Phase 1, a reference HMM profile is either supplied by the user or built with hmmbuild from family sequences, then used to retrieve, cluster and sample homologous natural sequences from the Atlas into a curated training dataset. Phase 2, that family-specific corpus adapts a ProGen2 language model. Phase 3, the fine-tuned model generates candidate sequences, which pass through quality control and structural filtering to a ranked cohort carrying structural and catalytic-site annotations.

**Table S1** Effect of protein language model representation on final-round MLDE hit rate. Values denote the paired mean difference in hit rate between ESM-C (600M) and ESM-2 (650M) across shared campaigns for each surrogate–acquisition configuration. The comparison is paired by dataset and so runs over datasets rather than over cells: of the 18 datasets carrying platform arms, the two that are saturated at both embeddings (`cas12f` and `sacas9`) are excluded, leaving the 16 reported here. Two of those 16, `creilov` and `mtag`, are saturated at ESM-2 only, so their pair contains one saturated cell. The 30 informative cells used for the reference comparison in Section 4.3 are a different count of the same grid, being the 36 dataset–embedding cells less the six individually saturated ones.

| Configuration | Mean difference | ESM-C wins |
|---|---|---|
| Kermut + EI | $-0.0184$ | 4/16 |
| Kermut + greedy | $-0.0207$ | 7/16 |
| RF + EI | $-0.0137$ | 5/16 |
| RF + greedy | $+0.0079$ | 7/16 |

**Table S2** Discrimination of experimentally active and inactive enzymes by COMPSS and its individual components across benchmark subsets. AUC-ROC values are reported for COMPSS, ESM-2 log-likelihood, and ProteinMPNN. Confidence intervals for COMPSS represent 95% bootstrap percentile intervals from 10,000 resamples. The Table 1 subset corresponds to round 2 after exclusion of the 16 CuSOD `pre-test` sequences.

| Subset | $n$ | Base rate | COMPSS AUC-ROC | ESM-2 AUC-ROC | ProteinMPNN AUC-ROC |
|---|---|---|---|---|---|
| Table 1 (round 2) | 139 | 65% | 0.747 [0.66, 0.83] | 0.673 | 0.765 |
| CuSOD | 67 | 70% | 0.781 [0.64, 0.91] | 0.706 | 0.788 |
| MDH | 72 | 61% | 0.694 [0.56, 0.81] | 0.653 | 0.720 |
| Rounds 1–2 | 296 | 43% | 0.713 [0.65, 0.77] | 0.678 | 0.700 |
| All sequences | 440 | 48% | 0.774 [0.73, 0.82] | 0.744 | 0.752 |
| Round 3 selected[†] | 144 | 58% | 0.882 [0.82, 0.93] | 0.846 | 0.842 |

[†] Round 3 was not treated as a held-out evaluation set. These sequences were selected by the original study using an ESM-1v–ProteinMPNN filter closely related to COMPSS. Evaluation of this subset is therefore near-circular and is reported only as a consistency check.

### Supplementary Results

Three analyses are reported here rather than in the main text, to keep the main Results to the headline findings. Each is referenced from the section it belongs to.

#### S1. Retrieval yield across the corpus and its constituents

To place the corpus size in context, one PETase profile was run against the Atlas and three subsets of it at identical thresholds with no cap on hits (Table S7).

The profile here is a 266-position build from a concatenated literature alignment. It is *not* the 290-position family profile used above, and the two are not interchangeable: against V3 at the same thresholds

**Table S3** Fine-tuning perplexity ratios under both scoring formats. Values are geometric means of fine-tuned over base perplexity, so a value below 1 means fine-tuning made the sequence more likely. **Bare** scores the amino acid sequence alone; **direction markers** uses ProGen2's own N-to-C and C-to-N tokens, which are pretrained in both arms and are the format the fine-tune was trained in, and is the primary format reported in Table S6. Sets are the family's own held-out corpus, the characterised enzymes that pass its profile, and the near-target enzymes of a neighbouring EC class. Counts are the sequences surviving profile screening and leakage exclusion (Table 1); the laccase and PETase (V2) families are the signal-peptide trimmed runs. The format changes the sign of the control in three of the four families, which is why both are reported.

| Family | Format | Control (own corpus) | On-target (in profile) | Near-target |
|---|---|---|---|---|
| CCO | Bare | 1.515 ($n$=119) | 0.915 ($n$=6) | 1.637 ($n$=10) |
| CCO | Direction markers | 0.523 ($n$=119) | 0.224 ($n$=6) | 0.353 ($n$=10) |
| Laccase | Bare | 1.055 ($n$=261) | 1.154 ($n$=5) | 1.946 ($n$=22) |
| Laccase | Direction markers | 0.735 ($n$=261) | 0.837 ($n$=5) | 1.715 ($n$=22) |
| PETase (V2) | Bare | 3.090 ($n$=79) | 0.995 ($n$=7) | 8.528 ($n$=57) |
| PETase (V2) | Direction markers | 1.887 ($n$=79) | 0.320 ($n$=7) | 9.846 ($n$=57) |
| PETase (V3) | Bare | 1.795 ($n$=115) | 0.466 ($n$=5) | 5.834 ($n$=53) |
| PETase (V3) | Direction markers | 0.799 ($n$=115) | 0.195 ($n$=5) | 2.692 ($n$=53) |

**Table S4** Zero-shot variant-effect scoring against three ProteinGym assays, in depth. Each cell is the Spearman's $\rho$ between predicted and measured effect over the full published variant set, beside the value published for the same checkpoint. Multi-site variants are reconstructed additively, as described in Section 2.2, except on BLAT, which contains no multi-site variants.

| Assay | Model | Variants | EnzymeOS | Published | $\Delta$ |
|---|---|---:|---:|---:|---:|
| BLAT_ECOLX_Stiffler_2015 | ESM-1v | 4,996 | 0.6684 | 0.668 | $+0.0004$ |
| | ESM-2 (650M) | 4,996 | 0.7315 | 0.731 | $+0.0005$ |
| GFP_AEQVI_Sarkisyan_2016 | ESM-1v | 51,714 | 0.0981 | 0.098 | $+0.0001$ |
| | ESM-2 (650M) | 51,714 | 0.1078 | 0.108 | $-0.0002$ |
| SPG1_STRSG_Olson_2014 | ESM-1v | 536,962 | 0.2375 | 0.237 | $+0.0005$ |
| | ESM-2 (650M) | 536,962 | 0.3008 | 0.301 | $-0.0002$ |

the 266-position profile returns 3,011,679 filtered hits from 48,104,494 raw domain rows, against 56,961 from 9,589,563 for the family profile. The rows of Table S7 share one profile and are comparable with each other; they are not comparable with the counts above.

table

These ratios are internal to the corpus and are not depth relative to an independent database. The Logan complete open reading frames are one of the five sources V2 concatenates, and V2 is contained in V3, so the Logan rows return substantially the same sequences the Atlas does rather than a separate set. What the comparison measures is the marginal yield of the merge: assembling the other four sources and the sixteen-database V3 half around the largest constituent, then deduplicating, returns **2.5 times**

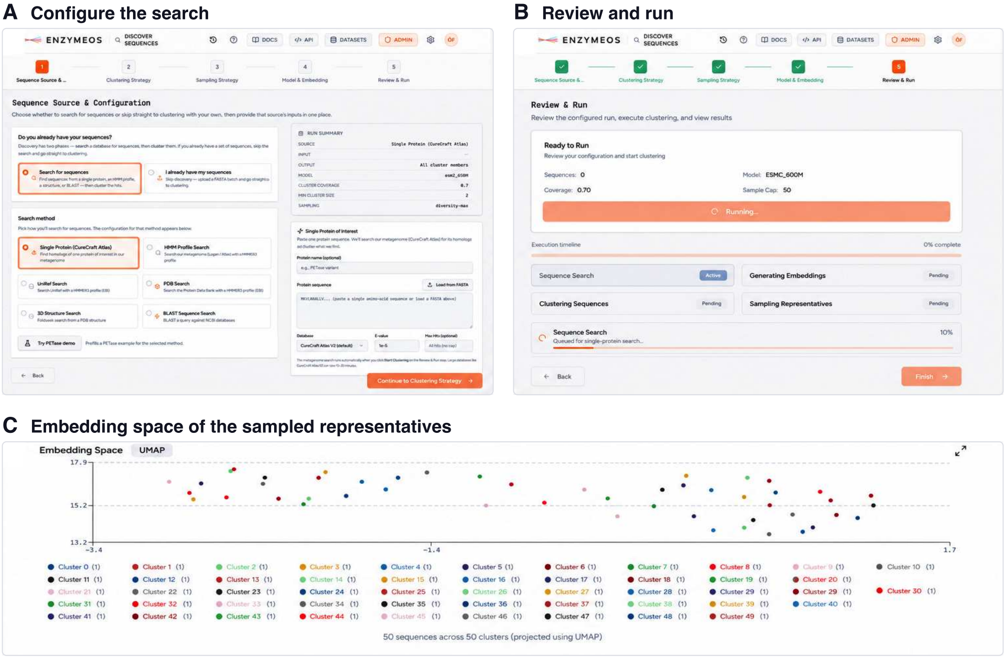



**Figure S5** (A) The initial configuration interface for sequence mining. Users can specify their sequence source and select from multiple search methodologies: an HMM profile search of the CureCraft Atlas, a BLAST search of NCBI databases from a single query sequence, or a Foldseek structure search of public structure repositories. (B) The execution monitoring dashboard. This interface provides real-time tracking of the automated downstream pipeline, displaying the progression from sequence retrieval to pLM embedding generation, clustering, and representative sampling. (C) An interactive UMAP projection of the sequence embedding space. Mined sequences are visualized and colored according to their cluster assignments, allowing researchers to explore the resulting protein landscape.

Alt text: Three screenshots of the Discovery module interface. Panel A, the search configuration form, with fields for the sequence source and a choice of search method: HMM profile search of the CureCraft Atlas, BLAST search of NCBI databases from one query sequence, or Foldseek structure search of public structure repositories. Panel B, the run monitoring dashboard, showing the stages of the downstream pipeline in order, from sequence retrieval through embedding generation, clustering and representative sampling, each with its own progress state. Panel C, an interactive UMAP scatter plot of the sequence embedding space, with points coloured by cluster assignment.

its filtered hits, and V3 returns twice V2. The 29-fold ratio against Logan clustered at 50% compares a redundant corpus with a dereplicated one and measures redundancy as much as coverage.

Two cautions apply to every number in the table. Raw domain rows and filtered hits are different quantities, and an earlier internal figure that conflated them was an order of magnitude out; only the filtered column is comparable to a sequence count. And the Atlas is not uniformly gene-complete (Supplementary Methods 6.1.1), so part of its yield is partial-domain matches a completeness-filtered corpus cannot return. The coverage threshold removes fragments that fail it, not fragments as a class.

We did not run a comparison against UniRef, and no independent corpus was benchmarked at all, so this paper makes no claim about retrieval depth relative to databases outside the Atlas.

**Table S5** Long-assay cells rescored from the published model weights independently of both pipelines. Seven of the eight rows are cells where the platform and the published reference table disagree by more than 0.01. The eighth, BRCA2 with ESM-2 (650M), agrees to within 0.0006 and is shown because it is the companion cell to the BRCA2 row whose deviation the window rule explains. **Platform** is the value from the platform's own sweep; **window rule** columns are the independent reimplementation under each convention described in the text; **published** is the ProteinGym reference table. Every value is Spearman's $\rho$ against the assay's measured scores over its full variant set.

| | | | **Reimplementation** | | |
|---|---|---|---|---|---|
| **Assay** | **Model** | **Platform** | **platform rule** | **reference rule** | **Published** |
| KCNH2 (1,159 aa) | ESM-1v | 0.2328 | 0.2328 | 0.2442 | 0.216 |
| | ESM-2 (650M) | 0.5112 | 0.5112 | 0.5119 | 0.280 |
| SCN5A (2,016 aa) | ESM-1v | 0.1653 | 0.1653 | 0.1647 | 0.217 |
| | ESM-2 (650M) | 0.1224 | 0.1224 | 0.1210 | 0.183 |
| HCV pol. (3,033 aa) | ESM-1v | 0.6221 | 0.6221 | 0.6154 | 0.637 |
| | ESM-2 (650M) | 0.1307 | 0.1307 | 0.1331 | 0.116 |
| BRCA2 (3,418 aa) | ESM-1v | 0.1540 | 0.1540 | **0.1830** | **0.183** |
| | ESM-2 (650M) | 0.5106 | 0.5106 | 0.5104 | 0.510 |

**Table S6** Paired perplexity ratios, fine-tuned over base, geometric mean. Values below 1 mean fine-tuning made the sequence more likely. Leaked sequences are excluded throughout, so the on-target $n$ here is the **Evaluated** column of Table 1.

| **Family** | **Control** | **On-target** | **Near-target** | **Verdict** |
|---|---|---|---|---|
| | (own corpus) | (in profile) | | |
| CCO | 0.523 ($n$=119) | 0.224 ($n$=6) | 0.353 ($n$=10) | learned |
| Laccase | 0.735 ($n$=261) | 0.837 ($n$=5) | 1.715 ($n$=22) | learned |
| PETase (V2) | 1.887 ($n$=79) | 0.320 ($n$=7) | 9.846 ($n$=57) | contradictory |
| PETase (V3) | 0.799 ($n$=115) | 0.195 ($n$=5) | 2.692 ($n$=53) | learned |

#### S2. Specificity is family-dependent

The four families disagree about specificity, and the disagreement is the more useful finding. Under the V2 PETase checkpoint near-target cutinases collapse by 9.85-fold, and under laccase near-neighbours degrade by 1.72-fold. Under CCO they *improve* by 2.83-fold, as much as the on-target enzymes do, and bacterial and fungal on-target enzymes are indistinguishable at 0.223 against 0.226. That checkpoint made everything in the superfamily more likely instead of specialising. A single pooled figure across twenty families would describe none of these cases, which is why we report per family and did not extend the sweep.

#### S3. Acquisition strategy and protein representation

Acquisition strategy and protein representation produced smaller and less consistent effects than surrogate selection. Across paired embedding comparisons, the ESM-C–ESM-2 final-round hit-rate

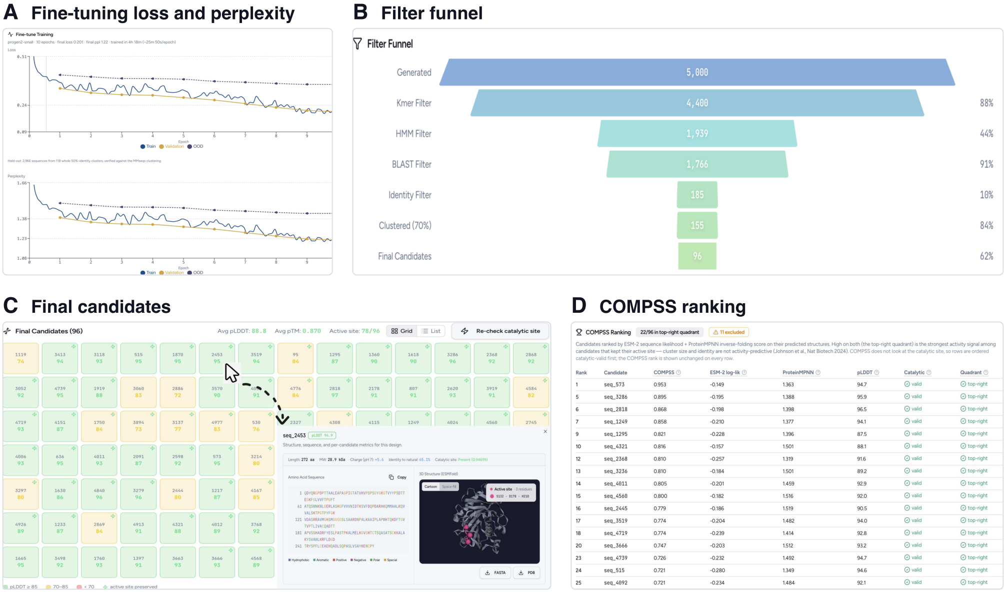



| Rank | Candidate | COMPSS | ESM-2 log-lik | ProteinMPNN | pLDDT | Catalytic | Quadrant |
| --- | --- | --- | --- | --- | --- | --- | --- |
| 1 | seq_573 | 0.953 | -0.149 | 1.363 | 94.7 | valid | top-right |
| 5 | seq_3286 | 0.895 | -0.195 | 1.388 | 95.9 | valid | top-right |
| 6 | seq_2818 | 0.868 | -0.198 | 1.398 | 96.5 | valid | top-right |
| 7 | seq_1249 | 0.858 | -0.210 | 1.377 | 94.1 | valid | top-right |
| 9 | seq_1295 | 0.821 | -0.228 | 1.396 | 87.5 | valid | top-right |
| 10 | seq_4321 | 0.816 | -0.157 | 1.501 | 88.1 | valid | top-right |
| 12 | seq_2368 | 0.810 | -0.257 | 1.319 | 91.6 | valid | top-right |
| 13 | seq_3236 | 0.810 | -0.184 | 1.501 | 89.2 | valid | top-right |
| 14 | seq_4011 | 0.805 | -0.201 | 1.459 | 92.9 | valid | top-right |
| 15 | seq_4560 | 0.800 | -0.182 | 1.516 | 92.0 | valid | top-right |
| 16 | seq_2445 | 0.779 | -0.186 | 1.519 | 90.5 | valid | top-right |
| 17 | seq_3519 | 0.774 | -0.204 | 1.482 | 94.0 | valid | top-right |
| 18 | seq_4719 | 0.774 | -0.239 | 1.414 | 92.8 | valid | top-right |
| 20 | seq_3666 | 0.747 | -0.203 | 1.512 | 93.2 | valid | top-right |
| 23 | seq_4739 | 0.726 | -0.232 | 1.492 | 94.7 | valid | top-right |
| 24 | seq_515 | 0.721 | -0.280 | 1.349 | 94.6 | valid | top-right |
| 25 | seq_4092 | 0.721 | -0.234 | 1.484 | 92.1 | valid | top-right |

**Figure S6 High-throughput computational enzyme design.** (A) Model optimization module showing fine-tune training metrics, including loss and perplexity plots across training, validation, and out-of-distribution (OOD) data sets, used for monitoring model convergence and generalization (B) Hierarchical pipeline overview illustrating multi-stage data filtering efficiency and resulting sequence, structure, and cluster counts across the funnel. (C) Interactive candidate grid and detail view, enabling simultaneous multi-parameter filtering and visualization of protein structure, sequence, and identified active sites for priority candidates. (D) Comprehensive prioritization table sorting candidates by COMPSS ranking, inverse-folding log-likelihood, and structural quality scores, defining the final selection cohort.

Alt text: Four screenshots of the Design module interface. Panel A, fine-tuning metrics, with loss and perplexity curves over ten epochs for the training, validation and out-of-distribution sets. Panel B, the filtering funnel, showing each stage of quality control with the sequence, structure and cluster counts that survive it, narrowing from the generated pool to the final cohort. Panel C, a candidate grid beside a detail view, with filter controls for several parameters at once and a rendering of the selected candidate's structure, sequence and identified active site. Panel D, the prioritisation table, with one row per candidate and sortable columns for COMPSS rank, inverse-folding log-likelihood and structural quality scores.

difference ranged from $+0.0079$ for random forest with greedy acquisition to $-0.0207$ for Kermut with greedy acquisition, with the direction of the effect changing across configurations (Supplementary Table S1). Thus, the benchmark did not support a systematic performance advantage for either protein representation.

#### S4. Two decisions that changed the fine-tuning answer

An earlier internal measurement found the hypothesis false. The difference comes down to two choices rather than to any change in the models, and both are worth stating because they are easy to get wrong. The first is which enzymes are scored. Selecting an evaluation set by Enzyme Commission number looks reasonable until the numbers are checked: only 6 of 94 reviewed Swiss-Prot laccases pass the laccase family's own HMM profile at the thresholds that built its training data (Table 1). The other 88 are almost all plant and fungal, while the Atlas is metagenomic and dominated by bacteria and archaea. Scoring them measures something real, but not this hypothesis, and the taxonomic split

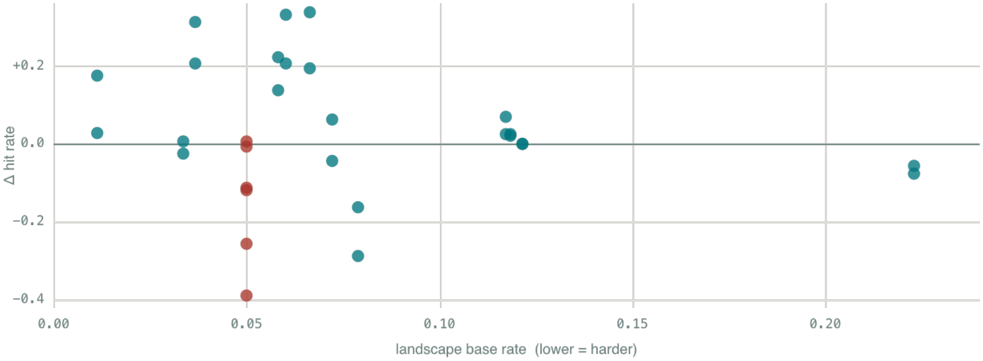


**Figure S7 Surrogate model performance depends on landscape difficulty and library design.** Each point represents an informative benchmark cell, with the horizontal axis indicating the landscape base rate (lower values correspond to more difficult searches) and the vertical axis showing the difference in hit rate between Kermut and random forest under greedy acquisition. Colors denote single-mutation and combinatorial libraries. Positive values indicate superior performance of Kermut. The advantage of Kermut is concentrated in more challenging single-mutation landscapes, whereas random forest performs more favorably on combinatorial libraries.

**Table S7** Profile hits for the same query at identical thresholds. Raw hits are HMMER domain rows before filtering; filtered hits are sequences satisfying all three criteria of Table S9. The two quantities differ by more than an order of magnitude and should not be compared across rows interchangeably. Every row is the Atlas or part of it: V2 is contained in V3, and the Logan complete open reading frames are one of the five sources V2 concatenates (Section 6.1.1). No corpus independent of the Atlas was benchmarked.

| Corpus | Raw domain rows | Filtered hits | Relative |
| --- | ---: | ---: | ---: |
| CureCraft Atlas V3 | 48,104,494 | 3,011,679 | 1.00× |
| CureCraft Atlas V2 | 12,557,704 | 1,513,915 | 0.50× |
| Logan, complete unclustered | 9,964,855 | 1,220,312 | 0.41× |
| Logan, clustered at 50% | 919,904 | 103,766 | 0.03× |

runs as that predicts: prokaryotic enzymes improve to 0.346 while plant and fungal ones degrade to 1.507. The second is sequence format. Scoring the bare amino acid sequence leaves the base arm near its pretraining distribution while pushing the fine-tuned arm out of the format it was trained in; scoring with ProGen2's own direction markers, which are pretrained in both arms, is fair to both. This is not cosmetic: it reverses the sign of the positive control on three of the four families. We report both formats throughout (Supplementary Table S3) and treat the direction-marker format as primary because it is fair, not because it is friendlier. It makes the near-target result worse.

#### S5. Window-rule investigation on the long assays

To test whether that accounts for the discrepancies we rescored all four proteins from the published weights under both rules, independently of the platform and of the reference pipeline (Table S5). The reimplementation reproduces the platform's value in all eight rows to four decimals. For ESM-1v on BRCA2 the reference rule returns 0.1830 against a published 0.183, so there the window construction accounts for the deviation in full. In the other six discrepant cells *neither* rule reproduces the published value: on KCNH2, ESM-2 (650M) scores 0.5112 under the platform's rule and 0.5119 under the reference's, against a published 0.280. Because the same reimplementation recovers a published figure exactly on BRCA2, these six are unlikely to be an artefact of our scoring, and we report them as unreconciled rather than as platform error. One candidate explanation is that the published figures for these two baselines were not recomputed when the assays were last revised, which would be consistent with ESM-C, a more recent addition to the reference set, agreeing on every long assay. We have not established that and it should not be read as established.

#### S7. Disjoint identity bands in the V2 PETase family

The V2 PETase family shows why we do not present this as a clean positive. That checkpoint got worse on its own held-out corpus, at 1.887, while its literature enzymes improved 3.13-fold. The two sets occupy disjoint regions: the corpus sits between 17.9% and 42.4% identity to the family seed, and not one of its 79 held-out sequences reaches the 45.9% to 50.7% band the literature enzymes occupy. On the larger V3 corpus those regions overlap, which is the most direct evidence we have that the earlier negative results were about corpus coverage rather than the hypothesis. We stop short of calling it causal: the 29k sibling family that would serve as the paired baseline fails preflight, its own Pfam profile matching only 44% of its training representatives. This is a comparison between two PETase families, not a controlled experiment on corpus size.

### Supplementary Methods

This section carries the full protocols behind the Methods summarised in the main text: tool invocations, thresholds, hyperparameters and the calibration runs, written so that each benchmark can be rerun from it. Section numbering follows the main-text Methods.

#### Discovery Module

The discovery module mines natural sequences from the CureCraft Atlas by profile homology search, and offers two further search modalities that run against external databases rather than against the Atlas: BLAST against NCBI databases from a single query sequence, and Foldseek against public structure repositories.

##### *Corpus construction*

Searches run against the CureCraft Atlas, a metagenome-dominated protein corpus assembled in two stages. The V2 corpus concatenates five upstream sources to approximately 10.90 billion sequences: Logan v1.1 assemblies [38] at 3.93 billion, the non-human subset of Logan-50 [38] at 3.00 billion, the Open MetaGenome corpus [39] at 1.26 billion, MGnify [40] at 2.46 billion, and a collection of coding sequences from approximately 450,000 publicly deposited metagenome-assembled genome files at 0.25 billion. That last collection was aggregated in-house from public assembly files; it has no single upstream publication, its terms of use are unresolved, and it is therefore excluded from any redistribution (see

Data availability). The concatenated corpus is then deduplicated across sources with `seqkit rmdup` and records containing ambiguous residues are discarded, yielding 8,140,934,118 sequences in 2,550 shards. V3 is constructed by combining V2 with a filtered version of the DeepClust database described by Buchfink et al. [41], which comprises sixteen public databases and initially contains 19,388,011,922 sequences. As in V2, prior to merging, DeepClust sequences containing ambiguous residues (`X`) or having lengths outside the range of 30–15,000 residues were removed, leaving 18,801,353,869 sequences. Rather than deduplicating the combined corpus as a whole, we identified the sequences shared by the two sets by sequence hash (940,066,570 distinct sequences), removed them from DeepClust, and concatenated the remaining 17,861,287,299 with V2, yielding **26,002,221,417 sequences** in the final searchable CureCraft Atlas. A small number of exact duplicates within individual sources remain.

Two properties of this corpus bear on how retrieval results should be read.

First, **gene completeness is not uniform**. Of the upstream sources, only the Logan v1.1 assemblies were restricted to complete open reading frames, by Prodigal's `partial==00` flag. The V3 half applies length and ambiguity filters but no completeness criterion, so roughly two thirds of the corpus may contain fragments. Profile searches against it therefore return partial-domain matches that a gene-complete corpus would not, and coverage thresholds rather than corpus composition are what exclude them.

Second, deduplication is at the level of sequence, not identifier. Records sharing an accession but differing in sequence are retained separately.

##### Reproducibility of the corpus build.

The V2 shard set is archived and independently counted, and its construction stages are recoverable from the shard naming convention, but the orchestration scripts that produced it were never committed. We therefore describe the V2 build as executed rather than as reproducible, and report only the current build. Tool versions and thresholds for its deduplication and residue-filtering steps are not recorded.

#### *Clustering cascade*

The corpus is clustered in a cascaded fashion at successively lower identity thresholds to produce representative sets for retrieval and for downstream training. **Each stage clusters the previous stage's representatives, not the raw corpus**, so the stages compose: the 50% stage operates on the output of the 90% stage rather than on all 26 billion sequences.

**Table S8** Clustering cascade on the V3 corpus. Each stage takes the preceding stage's representative set as input.

| Stage | Input sequences | Representatives |
| --- | ---: | ---: |
| 90% identity | 26,002,221,417 | 11,529,083,865 |
| 50% identity | 11,529,083,865 | 5,610,927,606 |

Clustering was performed on the MareNostrum 5 supercomputer using DIAMOND in linear-clustering mode with a greedy vertex-cover resolution step, leveraging multi-node parallel computing. At 90%

sequence identity, clustering was performed in a single round at DIAMOND's default `faster` sensitivity, consuming approximately 438,000 CPU-hours. Due to the three-day scheduler wall-time limit, the greedy vertex-cover step was completed separately using intermediate files generated during the alignment phase. At 50% identity, clustering employed a three-round cascade of increasing sensitivity (cluster steps `faster_lin`, `fast_lin` and `linclust-40_lin`), where the representative sequences from each round served as input to the subsequent round, consuming approximately 134,000 CPU-hours. Although DIAMOND normally executes this cascade automatically, we performed each round manually as a separate clustering step to accommodate the scheduler's wall-time constraints.

##### *Search thresholds*

A profile hit must satisfy all three criteria in Table S9 simultaneously; candidates failing any one are discarded.

**Table S9** Retrieval thresholds applied to HMMER domain-table output. Coverage is the mapped target region, from alignment start to end inclusive, divided by the full query profile length.

| Criterion | Threshold | Note |
| --- | --- | --- |
| E-value | $< 10^{-5}$ | user-adjustable |
| Bit score | $\geq 40$ | |
| Query coverage | $> 0.70$ | excludes fragmented local homology |

##### *Sequence-based Search*

Sequence-based queries against the CureCraft Atlas are executed with HMMER [14]. Specifically, an HMM profile search is performed if a user-provided profile is available. In the absence of a dedicated HMM profile, users may provide Pfam or PANTHER accession IDs, allowing the platform to automatically retrieve the corresponding profile to execute the search. An HMM hit is a domain alignment satisfying all three criteria in Table S9 simultaneously. Where no profile is available for a target, the platform can build one with `hmmbuild` from a supplied set of family sequences and then search the Atlas with it; this is the route the family-preparation pipeline takes (Supplementary Figure S4). The Atlas is therefore always searched with a profile. A single query sequence on its own is not a profile, and in that case the platform instead employs the BLAST+ suite [42] to query NCBI databases for relevant homologs, which is a search of those databases rather than of the Atlas.

##### *Structure-based Search*

Because protein tertiary structure is typically more conserved than primary sequence, the platform incorporates structure-based search capabilities to identify remote homologs that sequence-only methods may overlook. These structural queries are executed utilizing Foldseek API [18], enabling ultra-fast alignments across comprehensive structural repositories. This includes both experimentally determined models in the Protein Data Bank (PDB) [19], as well as proteome-scale predicted structures housed within ESMAtlas [3] and AlphaFold DB [20].

##### *In Silico Validation and Functional Profiling*

To rigorously evaluate the operational efficiency and retrieval precision of the Discovery Module, we established an automated downstream validation pipeline. Following the initial query execution, the expansive sequence pools mined from the CureCraft Atlas undergo redundancy reduction to isolate a diverse set of representative candidates. This is achieved by clustering the raw sequence outputs at a 70% sequence identity threshold using CD-HIT [15]. For benchmarking the PETase case study, the top 1,000 representative cluster center sequences from each respective query method were extracted for extensive structural and functional characterization.

To assess structural viability and topological conservation, three-dimensional representations of the extracted cluster centers are generated using ESMFold2-Fast [4]. ESMFold2-Fast is an all-atom structure predictor of approximately 6.5 billion parameters that employs a diffusion-based architecture conditioned on representations from ESMC, a protein language model that learns contextual representations of protein sequences. The model predicts structures directly from single sequences without requiring multiple sequence alignments. Although ESMFold2-Fast is the default structure prediction model on the platform, the structures behind the discovery benchmark reported in this study were predicted with ESMFold v1 [3], which the platform also offers, and were run on an external high-performance computing cluster rather than through the platform. The structural confidence of the predicted candidates is assessed using predicted local distance difference test (pLDDT) scores. Global structural similarity is subsequently evaluated by aligning the predicted structures against a reference target fold (e.g., the IsPETase crystal structure) using TM-align [17]. The resulting TM-scores serve as a metric for assessing the conservation of the canonical fold associated with the target enzymatic function.

Beyond structural homology, the pipeline validates the catalytic identity of the retrieved candidates using the Contrastive Learning-enabled Enzyme Annotation Network (CLEAN) [16]. By predicting precise Enzyme Commission (EC) numbers directly from the representative primary sequences, this functional profiling step enables the quantitative mapping of sub-class enrichment. This methodology ensures the platform can definitively distinguish highly specific target enzymes—such as PET hydrolases (EC 3.1.1.101) and cutinases (EC 3.1.1.74)—from broader, off-target esterase populations, successfully filtering the discovery pool into a functionally validated corpus optimized for downstream generative fine-tuning.

#### Scoring Module

To evaluate the functional impact of single and multi-site amino acid substitutions without requiring task-specific experimental training data, the platform implements a zero-shot scoring module built on the Evolutionary Scale Modeling (ESM) family of protein language models. Three checkpoints are used in the evaluations reported here, each pinned by its published identifier: ESM-1v [2] (`esm1v_t33_650M_UR90S_1`, the first of the five released checkpoints), ESM-2 at 650M parameters [3] (`esm2_t33_650M_UR50D`), and ESM-C at 600M parameters [4] (`esmc_600m`). The platform resolves each identifier to a locally cached copy where one is present and otherwise downloads the published weights, so the identifier rather than a checksum is what fixes the model.

Variant effect prediction is executed utilizing the masked marginal probability approach, a standard independent-sites approximation framework that leverages the self-supervised training objective of the models to predict sequence fitness [2]. Mutations are programmatically parsed as discrete tokens and strictly validated against the reference wild-type sequence using 1-indexed coordinates. Substitutions failing wild-type validation or falling out-of-bounds are automatically flagged and skipped to ensure coordinate integrity.

For a validated target position in the wild-type sequence, the amino acid is replaced with a specialized <mask> token. The masked sequence is subsequently processed through a forward pass of the model, and the logits generated at the masked index are converted to log-probabilities via a log-softmax function.

Wild-type sequences longer than the models’ context are not scored in full-sequence context. Where the target exceeds 1,022 residues — the longest input ESM-1v’s learned positional embeddings accept once start and end tokens are added — each masked position is instead scored inside a 1,022-residue window around that position — centred on it, and shifted inward near either end so the window stays full width — and the window is tokenised afresh so that it carries start and end tokens of its own. The same rule is applied to ESM-2 and ESM-C, whose relative position encodings extrapolate beyond their training length but degrade in doing so. Targets at or below 1,022 residues are scored in full context, so the rule changes nothing for the large majority of assays; Section 4.2 reports its consequences for the long ones.

A single scoring request accepts at most 100,000 mutations. Assays larger than this must be submitted as several requests, which is safe for the scores themselves — a masked-marginal score depends only on the wild-type context and the substitution, never on the other mutations in the same request — but not for rank correlations, which the service computes over the mutations it received. Rank statistics for such assays were therefore recomputed once over the reassembled set rather than averaged across requests.

The predicted functional effect of a specific substitution is evaluated exclusively within the wild-type background context. The position-specific delta score is computed by subtracting the model’s log-probability of the wild-type residue from the log-probability of the mutant residue. For complex, multi-site variants, the module explicitly does not model epistatic interactions between mutated positions. Instead, it relies on an additive mutational landscape where the global variant score is defined as the sum of the independent per-position deltas. For a variant $\mathbf{x}^{\mathrm{mt}}$ carrying substitutions at the set of positions $T$,

$$s(\mathbf{x}^{\mathrm{mt}}) = \sum_{t \in T} \left[ \log p\big(x_t^{\mathrm{mt}} \mid \mathbf{x}_{\setminus t}^{\mathrm{wt}}\big) - \log p\big(x_t^{\mathrm{wt}} \mid \mathbf{x}_{\setminus t}^{\mathrm{wt}}\big) \right] \tag{2}$$

where $\mathbf{x}_{\setminus t}^{\mathrm{wt}}$ is the wild-type sequence with position $t$ alone masked. This is the masked-marginal score of Meier et al. [2] with one difference: there, all positions in $T$ are masked together in a single pass and each is conditioned on $\mathbf{x}_{\setminus T}$, whereas here each position is masked on its own against an otherwise intact wild-type. The two coincide for single substitutions.

Two consequences of this design bear on how the benchmark numbers below should be read. First, a multi-site variant is never submitted to the model as a sequence of its own: its score is reconstructed from the per-position scores of the substitutions it contains (Equation 2), so an assay is scored in as many forward passes as it has distinct mutated positions rather than as many as it has variants. The 536,962 variants of `SPG1_STRSG_Olson_2014`, for instance, are reconstructed from 1,045 distinct single-site substitutions over 55 positions, and the 51,714 variants of `GFP_AEQVI_Sarkisyan_2016` from 1,810 over 233 positions, where a substitution is identified by its position together with its wild-type and mutant residues. Second, this is a property of the scoring module and not of any one benchmark: it governs every assay containing multi-site variants, which is 69 of the 217 ProteinGym substitution assays, and the reported variant counts are therefore counts of reconstructed variants throughout. To establish that the reconstruction is faithful to the module's own direct scoring, 200 multi-site variants were additionally scored directly and compared against their reconstructed values, for each of the two multi-site assays reported below and both ESM models — four assay–model pairs, 800 comparisons in total. The two agreed exactly, to the precision of the stored scores, in every comparison.

Following the computation of the log-odds ratios, the module categorizes the directional effect of the mutations based on predefined empirical thresholds. Substitutions resulting in a $\Delta$ score $> 0.5$ are tentatively classified as functionally beneficial, scores $< -0.5$ as deleterious, and intermediate scores are classified as neutral. Finally, all successfully evaluated sequences are sorted in descending order by their composite delta scores for presentation within the platform interface.

#### *Quality-control filter cascade*

Generated sequences pass through a fixed cascade before any are folded. Each stage consumes the previous stage's survivors, and the counts in Table S10 are from the design run reported in Section 4.4.

**Table S10** Quality-control cascade, with the counts from the reported design run. Each stage's input is the preceding stage's output.

| Stage | Criterion | Surviving |
| --- | --- | ---: |
| Generation | ProGen2, temperature 0.5, top-$k$ 5 | 5,000 |
| $k$-mer heuristics | compositional and repeat filters | 4,400 |
| HMM profile | family profile at the corpus thresholds | 1,939 |
| BLAST | homology to a natural sequence | 1,766 |
| Sequence identity | novelty ceiling against natural neighbours | 185 |
| Clustering | 70% identity, representatives only | 155 |
| Plate selection | COMPSS rank, 96-well capacity | 96 |

The two largest reductions are the HMM profile stage, which enforces family membership, and the identity stage, which enforces novelty. They pull in opposite directions by design: a sequence too far from the family fails the profile, and one too close to a natural neighbour fails the identity ceiling.

#### *Perplexity evaluation protocol*

Fine-tuning is evaluated by scoring the same sequences under the stock checkpoint and the fine-tuned one, in a single container so that tokenizer, precision and truncation policy cannot differ between arms.

Comparisons are paired per sequence, and aggregates are geometric means of the fine-tuned-over-base perplexity ratio, because perplexity is itself a per-token geometric mean and an arithmetic mean over ratios lets one sequence describe a family.

Four arms are scored per family:

- a **control** drawn from the family's own held-out 50% identity clusters, which establishes whether the checkpoint learned its corpus at all;
- two **on-target** arms of characterised enzymes of the target activity, separated by whether they pass the family's own HMM profile at the thresholds that built its training corpus;
- a **near-target** arm of a neighbouring activity, which tests whether the model became specific or merely better at proteins in general.

Three classes of leakage are excluded from every reported number: the sequence the profile was built from, anything present in the fine-tuning corpus, and duplicate accessions collapsed **by sequence rather than by identifier**. The last is not incidental — the ten reviewed PETase accessions are only eight distinct proteins.

Sequences are scored in two text formats. The fine-tune sees only one form, so scoring a bare amino acid sequence leaves the base arm near its pretraining distribution while pushing the fine-tuned arm out of the format it was trained in. We therefore treat ProGen2's own direction markers, which exist in the stock vocabulary and are pretrained in both arms, as the primary format, and report the bare format alongside it. The choice is not cosmetic: it reverses the sign of the control on three of the four families.

##### Signal-peptide trimming.

Secretion leaders are a confound, because a fine-tuned model may simply learn a leader rather than a fold. Leaders were predicted with DeepSig under both Gram-negative and eukaryotic models and removed before re-scoring. **This control was applied to four of the six families and re-scored on two** — one laccase family and the V2 PETase family. Across the scanned families 945 sequences were examined and a leader was predicted in roughly a third of them, averaging 23 to 24 residues. Results from the two re-scored families are reported with their trimmed values; the remaining families are reported untrimmed, and the difference is not established for them.

#### MLDE Module Benchmarking

To evaluate the Machine Learning-Guided Directed Evolution (MLDE) module, we established a benchmarking strategy adapted from the EvolvePro framework [6]. Sequence representations are extracted utilizing pre-trained protein language models, specifically ESM-2 (650M parameters) [3] and ESM-C (600M parameters) [4]. These high-dimensional embeddings serve as input features for two surrogate models: a Random Forest (RF), configured using the optimized hyperparameters reported in the EvolvePro study, and Kermut [21], a Gaussian process (GP)-based regressor. For Kermut, we implemented the GP surrogate without the zero-shot prior mean used in the published method; specifically, no external zero-shot model scores were incorporated into the GP mean function. This isolates the contribution of the GP surrogate itself, while the effect of zero-shot information is treated separately as an independent experimental factor.

To ensure a rigorous and equitable comparative analysis, EvolvePro baseline experiments were successfully reproduced utilizing the standardized sequence embeddings generated directly by the EnzymeOS platform. While the original EvolvePro evaluations relied exclusively on a greedy acquisition function—which they identified as optimal—our EnzymeOS benchmarking expands this scope by systematically evaluating Expected Improvement (EI) and the greedy baseline to thoroughly explore exploration-exploitation trade-offs.

For the combinatorial benchmark, datasets were selected from CombinGYM [43] to provide broad coverage of the experimentally accessible sequence space while maintaining diversity in protein function. We retained landscapes for which the experimentally characterized variants covered more than 80% of the corresponding combinatorial search space, thereby minimizing the extent to which benchmark performance depended on unobserved regions of the library. Dataset selection was also stratified qualitatively by biological function to avoid over-representation of any single application class, such as antibody engineering or genome editing, and to obtain a functionally diverse benchmark panel. For several CombinGYM datasets, the nominal number of mutants reported in the accompanying metadata or web interface did not correspond exactly to the number of unique amino-acid sequences available in the downloaded data. Because multiple entries can therefore map to the same realized sequence, we defined the effective search-space size using the number of unique protein sequences after sequence-level deduplication rather than the nominal mutant count. Coverage thresholds and library-size statistics were calculated using this effective sequence space.

The computational simulation protocol comprises up to 10 independent iterations per dataset. Each simulated screening campaign extends up to 10 rounds, acquiring a budget of 16 sequence samples per round, with the initial round initialized via random selection. Crucially, unlike methodologies that train exclusively on single-site mutations to extrapolate multi-mutational effects, our protocol imposes no structural constraints on the initial training data. The randomly selected starting sequences for multi-mutant datasets are drawn from the full combinatorial space and may inherently encompass any level of complexity, including single, double, or higher-order variants. The evaluation utilizes an activity dataset derived from a specific protein family characterized by high sequence identity across variants, rather than a standard library of single-site mutations. Each variant within the dataset is binarized as a “high-activity” candidate based on a predefined empirical activity threshold. Specifically, the original activity thresholds defined in the EvolvePro baseline datasets were retained without modification. Conversely, for the multi-mutant CombinGYM datasets, the 95th percentile of the activity distribution was used to label high-activity variants. The AlignBio CaPETase [37] dataset is a single-mutation library outside the EvolvePro collection; its activity file was constructed for this work and labeled with a fixed threshold yielding a 7.2% high-activity fraction. Consequently, the mean proportion of high-activity variants across the single-mutation datasets was approximately 9.06%, whereas the multi-mutant datasets contained a more restricted high-activity pool of nearly 5%, aligning directly with the prescribed quantile cutoff. Model performance is subsequently quantified by evaluating the acquisition hit rate, defined as the percentage of actual high-activity variants successfully identified and ranked within the top 16 candidates during each successive active learning round.

To facilitate the high-throughput execution required for this benchmarking study, all sequence discovery and generative jobs were orchestrated programmatically via the EnzymeOS application programming interface (API), circumventing the scalability constraints inherent to manual graphical user interface (GUI) interactions. The benchmark comprises 180 runs, which decompose exactly: 144 platform runs, being the 18 datasets that carry platform arms at two embeddings across four surrogate and acquisition configurations ($18 \times 2 \times 4$), plus 36 reference runs, being the single EvolvePro reference arm on all 18 datasets at the same two embeddings ($18 \times 2 \times 1$). Fourteen of the 180 terminated at 8 or 9 campaigns following transient API failures during execution. Because campaign indices are seeded identically across arms, each contrast is computed over the campaign indices both arms completed, preserving exact pairing rather than relying on an assumption about how a shortened run is distributed. All reported MLDE benchmark runs post-date the surrogate-fallback fix. Protein-language-model embedding identity was taken from each run's archived provenance rather than inferred from cache keys, and an audit of every cached embedding artifact read the stored vector widths directly and found none mislabelled, so this claim rests on the audit rather than on run dates. Hit rates for all 144 EnzymeOS platform runs were independently recomputed from the recorded variant selections and matched the archived benchmark values exactly. Recomputation of the reference arm is reported separately below, because it required a denominator correction and did not reproduce exactly.

#### Design Module

The EnzymeOS design module implements two distinct generative workflows—structure-based and sequence-based generation—to explore novel biocatalyst sequence spaces.

##### *Structure-Based Design*

Structure-based generation within the platform leverages inverse folding (IF) algorithms to engineer amino acid sequences that reliably fold into a predefined target topology. The module currently integrates ProteinMPNN [10] and ESM-IF1 [11]. Given the 3D backbone coordinates, these generative models predict the optimal amino acid at each residue position to maximize the thermodynamic stability of the fold. The module is configured to support advanced partial sequence redesign, enabling the strict conservation of specific functional motifs or essential catalytic residues. For heteromeric complexes, the platform's masking capabilities allow entire interacting chains to be computationally fixed while the target chain is redesigned, optimizing binding affinity and overall complex functionality.

##### *Sequence-Based Generation and Zero-Shot Inference*

Sequence-based design utilizes protein language models (pLMs) to synthesize novel sequences without relying on prior structural templates. For function-conditioned generation, the platform integrates ZymCTRL [9], deployed strictly for zero-shot inference. This architecture conditions sequence generation on a specified Enzyme Commission (EC) classification number, producing variants tailored to specific catalytic reaction classes.

To generate diverse variants conditioned on designated seed sequences, the platform utilizes the ProGen2 [8] model family. The system selects among three ProGen2 variants on training-set size and sequence length: ProGen2-small (151M parameters, 1,024-token context) for corpora under 100,000 sequences, ProGen2-medium (764M, 1,024) above that, and ProGen2-base (764M, 2,048) where sequences exceed the shorter context. Medium and base share a parameter count and differ in context length, so the choice between them is driven by sequence length rather than capacity. The fine-tuning run reported here used ProGen2-small.

#### *Automated Fine-Tuning and Quality Control Pipeline*

While zero-shot inference is supported, the platform implements an automated pipeline orchestrated with Nextflow [22] (Figure S4) for family-specific fine-tuning, adapting a framework similar to recent gene editor design methodologies [12]. To initiate this pipeline, homologous sequences are mined from the CureCraft Atlas.

These curated datasets are subsequently utilized to fine-tune the ProGen2 architecture. To prepare the training corpus, the curated sequences are first clustered at 50% and 90% sequence identity thresholds using MMSeqs2 [23]. The dataset is then partitioned into training, validation, and out-of-distribution (OOD) sets to ensure robust model evaluation. Specifically, to rigorously assess the model's ability to generalize to novel sequence spaces, 5% of the dataset is reserved as the OOD set based on the 50% identity clusters. The remaining sequences are subdivided into training and validation sets utilizing the 90% identity clusters.

To mitigate representation bias caused by overabundant homologous sequences, the training data is balanced by inversely sampling sequences proportional to their respective 90% cluster sizes. As a data augmentation strategy during fine-tuning, sequences are processed bidirectionally, presenting both N-to-C and C-to-N orientations to the model. The network weights are optimized utilizing the Adam optimizer, coupled with a cosine annealing learning rate schedule and an initial linear warmup phase.

During the generative inference phase, the fine-tuned pLM autoregressively synthesizes a predefined ensemble of candidate sequences. The stochasticity of this decoding process is governed by a tunable temperature parameter, enabling explicit control over the trade-off between sequence diversity (exploration) and functional fidelity (exploitation). Building upon the bidirectional data augmentation utilized during training, sequence generation is executed independently from both the N-to-C and C-to-N termini. Sequences synthesized in the reverse (C-to-N) orientation are subsequently reoriented to the standard N-to-C polarity prior to downstream analysis. To ensure the structural completeness of the generated variants, the autoregressive generation strictly terminates upon the emission of an end-of-sequence (EOS) token or upon reaching a predefined maximum sequence length constraint.

To ensure the biological viability and structural fidelity of the generated candidates, we implemented a strictly sequential, multi-step filtering pipeline. First, the initial pool is screened to immediately discard any sequences containing non-canonical or unknown amino acids. Next, degenerate sequences are removed by evaluating k-mer repetition thresholds. The surviving sequences are processed utilizing DeepSig [24] to trim signal peptides; this step shortens a sequence and does not by itself remove it. Length enters the pipeline in two distinct ways. A hard cap, set per family from that family's own length distribution as $\max(350, \lceil 1.10\, P_{99} \rceil)$ residues, removes run-on sequences. Separately, a soft penalty centred on 1.15 times the target length competes with cluster support in the ranking step described below; it reweights candidates and cannot on its own eliminate one. Following this, the pipeline applies consecutive alignment-based filters to guarantee homology and domain integrity: candidates are first discarded if their Hidden Markov Model (HMM) profile alignment yields a bit score below 40 or an alignment coverage under 70%, and subsequently eliminated if their BLAST query or target coverage falls below 80% against the training corpora. Candidates are then required to fall below a novelty ceiling of 75% sequence identity to their closest natural neighbour. This last filter is the single largest reduction in the cascade (Table S10).

Sequences that successfully navigate all primary filters are then clustered at a 70% sequence identity threshold. From this refined pool, representative sequences are sampled from the top $k$ most populated clusters and advance to *in silico* structural folding utilizing ESMFold [3]. Two structure-derived quality measurements are then recorded for every folded model. The first is predicted confidence, reported as pLDDT. The second is conservation of the catalytic residues: the reference structure is aligned to each candidate with TM-align, the annotated catalytic positions are mapped onto the candidate, and the candidate is annotated as site-conserved when the mapped residues match the reference residue identities. Alignment quality, as TM-score and RMSD, is recorded alongside each candidate. In the design run reported in this paper, both measurements are annotations carried forward with the candidate rather than gates: the delivered plate accordingly contains candidates below a pLDDT of 80 and candidates whose catalytic residues are not fully conserved (Section 4.4). Selection into the plate is by COMPSS [25] rank alone, up to the 96-well capacity.

##### *COMPSS-based in silico sequence ranking*

Candidate sequences were ranked using an independent reimplementation of COMPSS [25], which combines complementary sequence- and structure-based measures of protein plausibility. In our implementation, ESM-2 (650M) [3] log-likelihood and negated ProteinMPNN [10] negative log-likelihood were converted to within-pool empirical percentiles and averaged, such that higher COMPSS scores indicate candidates jointly favored by the sequence language model and their predicted structural backbone. Across all 440 assayed sequences, the two COMPSS axes correlated at $r = 0.646$, consistent with the approximately 0.6 correlation reported in the source study and indicating related but non-redundant signals.

Before reporting performance from our implementation, we first calibrated the evaluation pipeline against the source study. The validation harness reconstructed the published Table 1 statistics directly from the deposited data and reproduced all 18 reported cells, with a maximum absolute deviation of 0.004. This comparison corresponds specifically to 139 round-2 sequences after exclusion of the 16 CuSOD `pre-test` sequences. In addition, our ProteinMPNN scores showed close agreement with the deposited ProteinMPNN values across all 440 structures ($r = 0.9926$; mean absolute difference 0.017 after score orientation).

Following these calibration checks, COMPSS achieved an AUC-ROC of 0.713 (95% CI: 0.65–0.77) across the 296 held-out round-1 and round-2 enzymes at a 43% activity base rate, with percentile confidence intervals estimated from 10,000 bootstrap resamples. Pooling all 440 assayed sequences raises the apparent AUC-ROC to 0.774 (95% CI: 0.73–0.82), but that pool includes the 144 round-3 sequences described below and is therefore not the figure from which we draw inference. Performance of the composite relative to its individual components was not uniform across subsets (Supplementary Table S2); notably, within the 139-sequence Table 1 subset, ProteinMPNN alone achieved an AUC-ROC of 0.765 compared with 0.747 for the COMPSS composite. A higher AUC-ROC of 0.882 (95% CI: 0.82–0.93) was observed for the 144 round-3 sequences; however, this subset was excluded from inferential conclusions because the original authors had selected these sequences using an ESM-1v and ProteinMPNN-based filter closely related to COMPSS. Evaluation on this subset is therefore near-circular and was retained only as a consistency check.

Because ProteinMPNN scores depend on the structural backbone supplied to the model, we evaluated AlphaFold2- and ESMFold2-Fast-derived backbones separately. The primary validation arm used the AlphaFold2 structures distributed with the original study, enabling a like-for-like comparison with the deposited ProteinMPNN scores. In contrast, the EnzymeOS production pipeline generates structures directly from individual sequences using ESMFold2-Fast; these structures were not assumed to be equivalent in accuracy to AlphaFold2 predictions. We therefore refolded the same 139 Table 1 sequences using ESMFold2-Fast and rescored them with the identical COMPSS procedure, while recombining the AlphaFold2-derived scores over the same 139-sequence pool to preserve an identical percentile reference set. COMPSS achieved an AUC-ROC of 0.746 (95% CI: 0.65–0.83) using the pool-matched AlphaFold2 backbones and 0.756 (95% CI: 0.67–0.84) using ESMFold2-Fast backbones, indicating that backbone source did not materially alter COMPSS discrimination within this benchmark.

#### Compute and cost

The two-phase design (Figure 1) exists because the costs are lopsided. Phase 1 runs once per enzyme family: a profile search of the full Atlas fans out to one container per shard (6,829 for V3, 27–43 minutes end to end), and fine-tuning then takes hours to days depending on model size. Phase 2 reuses the cached checkpoint, and a repeated search with the same profile is served from a result cache, so a warm request pays only for generation, filtering, folding and ranking. Corpus construction and clustering are a one-off cost, given in Section 6.1.2. Two properties matter more than any single figure. Compute is not the dominant cost of a search: when workers read shards across a cloud-region boundary, data transfer cost about four times as much as the compute, and the ratio depends on where the scheduler places them. And run times are distributions rather than point estimates: folding 96 candidates took 623–645 GPU-seconds for PETase ($\sim$290 residues) but 31,140 GPU-seconds for a laccase, a fifty-fold spread driven by target length, cold starts and contention for GPUs. Costs are taken from the providers' billing records and timings from the GPU functions' own execution times. The platform's internal cost records were not used: they timed GPU work from submission, so queue wait was counted as compute, and they exceeded provider billing roughly tenfold when reconciled.

#### Platform implementation

The front end is React 19 and TypeScript built with Vite, and the server is Express on Node 20 with PostgreSQL reached through the Drizzle query builder. Redis carries background jobs and sessions. Object storage holds uploads, deliverables, per-family reference data and fine-tuned checkpoints; the database stores keys into that store rather than the files themselves, so the object store is the single source of truth and the database can be rebuilt without moving data.

Access is by session or by a personal access token presented as a bearer credential, and both resolve to the same role check, so an endpoint cannot be reached by one route and not the other. Requests carry an identifier through structured logs, error reports and metrics, which is what links a failure seen by a user to the job that caused it.

Compute backends are selected by environment variable, globally and per task, with a share parameter that splits a task's traffic deterministically between providers by hashing the job identifier. An incomplete selection refuses to start the server rather than defaulting to a provider, so a half-applied change fails at boot instead of silently routing work somewhere unintended. The selection in force, the breaker state and queue occupancy are reported at the health endpoint.

The interface is a client of the API, which is published as a generated OpenAPI description covering 135 operations and served with interactive documentation. A personal access token presented as a bearer credential lets a script call the same endpoints without a browser session, and a reference Python client ships with the code, so every result reported in this paper can be produced without the interface.

Releases run quality checks, the test suite, an image build and a deployment to a single container host behind a reverse proxy, with database migrations applied before the new image serves traffic. The suite is 3,987 tests across 354 files and runs on every change. A benchmark suite inside the application runs per-module acceptance checks against reference sets from PAZy, ProteinGym and EVOLVEpro and states the acceptance criterion for each. It is a regression check on the modules rather than a reproduction of the benchmarks in Section 4.

### Supplementary Note S1: use of large language models

The ISCB acceptable-use policy for large language models, which this journal follows, asks that any acceptable use be declared and documented with sufficient detail. This note is that documentation.

**Correcting and editing written text.** Assistance of the kind the policy groups with spell and grammar checking was used on prose throughout the manuscript: tightening sentences, fixing grammar, and making terminology consistent between sections written by different authors. Every sentence was read and accepted or rewritten by the author responsible for that section.

**Writing analysis and benchmarking code.** The benchmark harnesses, the analysis scripts that turn run outputs into the reported tables and figures, and the figure-building code were written with model assistance. The policy places responsibility for correct code with the researcher, and that code is released with this paper so that it can be inspected rather than taken on trust. The numbers it produces were cross-checked against the stored run artifacts.

**Finding inconsistencies.** Models were used as an evaluation aid in the sense the policy describes, to check reported values against the run records and to find places where the manuscript contradicted itself or the data. Several corrections in this paper came from that process, including a leakage-exclusion error in the fine-tuning experiment and a denominator correction in the reference comparison. Each was then verified by hand against the artifacts before any number was changed.

**What was not done.** No section of this manuscript was generated from a prompt and accepted as drafted text, and no model is listed as an author. Experimental design, the choice of what to measure, the interpretation of results, and every claim made here are the authors'.
